# Warming and melt-driven freshening reorganize DNA and RNA viromes in Antarctic sea ice

**DOI:** 10.64898/2026.12.01.770418

**Authors:** Chuan Zhai, Fraser Kennedy, Hao Yu, Yantao Liang, Vanessa Lucieer, Min Wang, Andrew McMinn

**Affiliations:** Institute for Marine and Antarctic Studies, University of Tasmania, Hobart, Australia; The Australian Centre for Excellence in Antarctic Science, University of Tasmania, Hobart, Tasmania, Australia; College of Marine Life Sciences, Institute of Evolution and Marine Biodiversity, Frontiers Science Center for Deep Ocean Multispheres and Earth System, and Key Lab of Polar Oceanography and Global Ocean Change, Ocean University of China, Qingdao, China; UMT-OUC Joint Centre for Marine Studies, Qingdao, China; Haide College, Ocean University of China, Qingdao, China

**Keywords:** Antarctic sea ice, climate warming, meltwater freshening, sea-ice virome, DNA viruses, RNA viruses, virus-host interactions, viral lysis

## Abstract

Antarctic sea ice is a climate-sensitive microbial habitat in which viruses may regulate host mortality, microbial succession, and carbon cycling. However, how sea-ice viral communities respond to warming and melt-associated freshening remains poorly understood, particularly across both DNA and RNA viruses. Here, we used metagenomic and metatranscriptomic sequencing to examine viral community responses in Antarctic bottom sea ice exposed to control, moderate warming (+1.5°C), and stronger warming (+4°C) treatments. The DNA and RNA viromes exhibited distinct, treatment-dependent responses. Under +1.5°C treatment, DNA viral richness increased relative to the control, largely due to a greater recovery of nucleocytoviricota viruses, whereas DNA viral alpha diversity declined as a few abundant vOTUs, including a dominant *Caudoviricetes* phage, reduced community evenness. RNA viruses showed their strongest response under +1.5°C, with the highest vOTU richness, diversity, and predicted virus-host associations, suggesting enhanced activity or detectability of eukaryotic viral interactions, including putative algal-virus associations. In contrast, the +4°C treatment caused pronounced restructuring of the DNA virome, with reduced vOTU richness, lower diversity, and dominance of *Gammaproteobacteria*-associated phages. This shift was accompanied by increased expression of lysis-related viral genes, evidence consistent with temperate-phage activation, altered bacterial defense profiles, and elevated host oxidative stress responses. RNA viral richness and diversity also declined from their +1.5°C maximum under +4°C, suggesting that extensive melt and habitat disruption may constrain parts of the active eukaryotic viral network. Together, these results reveal a nonlinear viral response to warming and freshening in Antarctic sea ice, in which moderate warming may transiently enhance eukaryotic and putative algal-virus interactions, whereas stronger warming and freshening shifts the system toward *Gammaproteobacteria*-phage dominance and increased lytic activity. Our findings suggest that viruses may play an active role in restructuring sea-ice microbial communities under climate-driven environmental change.

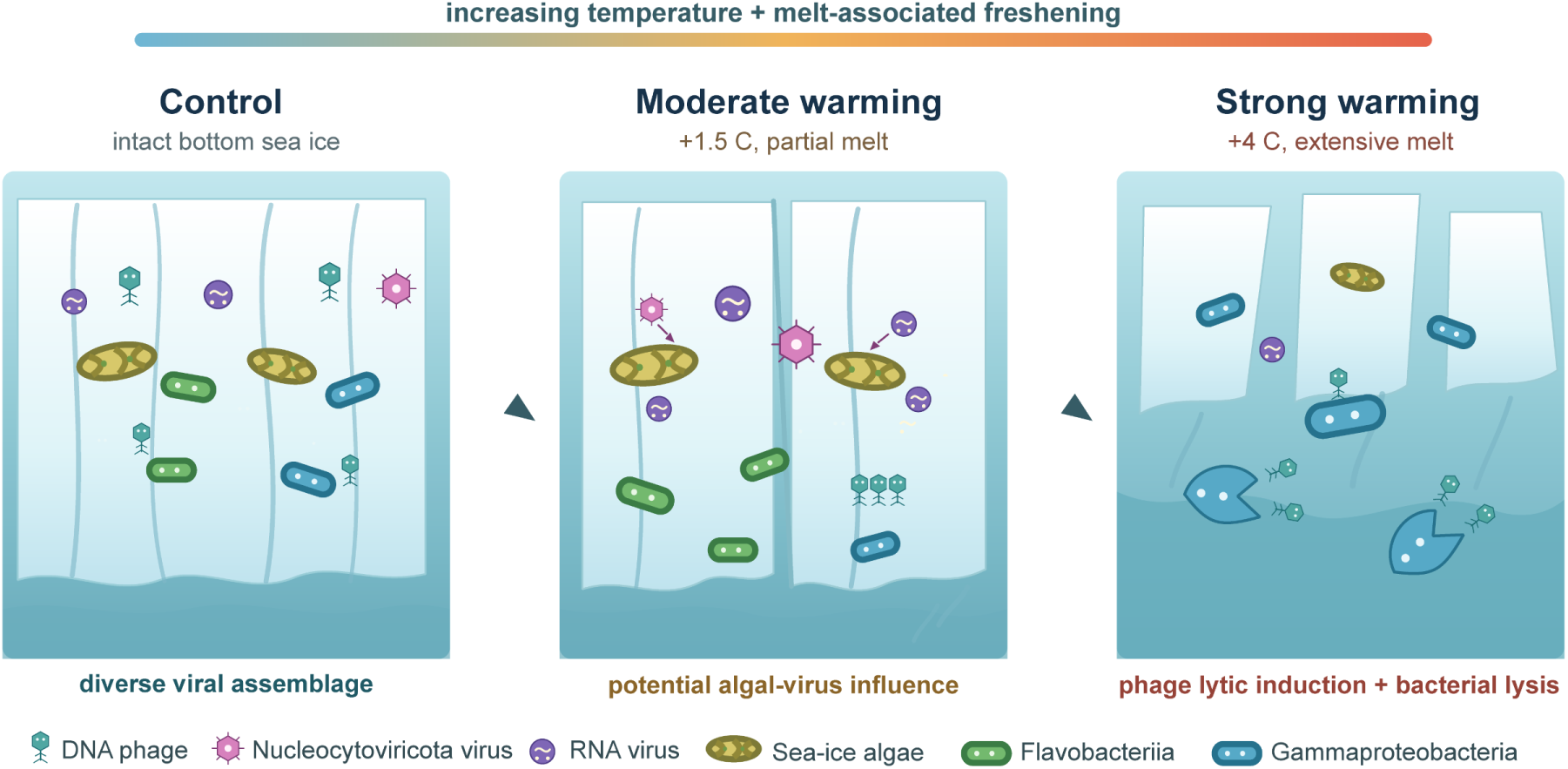
Graphical abstract. Conceptual model of Antarctic sea-ice viral responses along a warming and melt-associated freshening gradient. Intact unmelt bottom sea ice supports a diverse viral assemblage associated with heterogeneous sea-ice microhabitats. Under moderate warming (+1.5°C, partial melt), viral community structure shifts toward enhanced RNA viral signals and increased putative algal-virus interactions, suggesting a potential strengthening of virus-mediated influence on sea-ice algal dynamics. Under strong warming (+4°C, extensive melt), habitat loss and freshening are associated with a simplified viral assemblage, *Gammaproteobacteria*-associated phage dominance, lytic induction, bacterial lysis, and viral release. Together, the model highlights nonlinear DNA and RNA virome responses to sea-ice warming and melting, with potential consequences for microbial interactions and ecosystem functioning in Antarctic sea ice.

## Introduction

Viruses are now recognized as central regulators of marine microbial ecosystems rather than passive components of microbial diversity. By lysing host cells, altering host metabolism, mediating horizontal gene transfer, and redirecting organic matter through the viral shunt, marine viruses influence microbial community structure, nutrient recycling, and biogeochemical fluxes across the ocean (Breitbart et al., 2018; Fuhrman, 1999; Suttle, 2007). Genome-resolved viromics has further revealed that ocean viruses are extraordinarily diverse, taxonomically under-characterized, and biogeographically structured from local habitats to global ocean basins (Gregory et al., 2019; Roux et al., 2016). More recently, metatranscriptomic surveys have expanded this view to RNA viruses, showing that they are abundant, evolutionarily diverse, and potentially important contributors to plankton ecology and carbon cycling (Dominguez-Huerta et al., 2022; Zayed et al., 2022). However, compared with open-ocean and temperate coastal systems, polar sea-ice habitats remain poorly resolved in viral ecology, particularly with respect to how resident viral communities respond to rapid environmental change.

Antarctic sea ice is not only a physical component of the climate system, but also a seasonally extensive microbial habitat that supports key ecological functions in the Southern Ocean. Within its brine-channel network and bottom-ice layers, sea ice harbours microalgae, bacteria, archaea, fungi, protists, and viruses under steep gradients of temperature, salinity, nutrients, and light (Mock & Thomas, 2005; Thomas & Dieckmann, 2002). Sea-ice algae contribute substantially to primary production in the Antarctic sea-ice zone and provide an early-season carbon source for pelagic food webs during periods when water-column production is limited (Arrigo et al., 1997; Dalman et al., 2025). Viruses are an integral but still under-characterized component of this habitat. Antarctic sea ice can contain high viral abundances and measurable viral activity, including viral lysis of prokaryotes and protists, cold-active bacteriophage-host systems, and large viruses likely associated with eukaryotic hosts (Demina et al., 2022; Gowing et al., 2002; Luhtanen et al., 2018; Rocchi et al., 2022). Recent Antarctic virome studies further indicate that bacteriophages, nucleocytoviricota (NCV), and RNA viruses may all contribute to polar microbial dynamics, yet their ecological roles in sea ice remain far less understood than those in seawater (Miranda et al., 2016; Piedade et al., 2024; Sun et al., 2026; Zhai et al., 2025).

Understanding sea-ice viral ecology is increasingly urgent because Antarctic sea ice is being reshaped by climate-driven warming and melting. Although Antarctic sea ice has historically shown strong regional variability, recent record-low sea-ice conditions and evidence for a possible shift toward a lower-extent state highlight the vulnerability of this habitat to oceanic and atmospheric change (Espinosa et al., 2024; Massom & Stammerjohn, 2010; Purich & Doddridge, 2023). At the local scale, warming and melt-driven freshening alter brine connectivity, salinity, nutrient exchange, cell retention, and the physical architecture of the sea-ice microbial habitat. These changes can affect polar microbial physiology, including the growth, photophysiology, biochemical composition, and metabolic state of Antarctic sea-ice algae and associated microbial communities (Dawson et al., 2023; Torstensson et al., 2019). Because viruses depend on host abundance, host activity, encounter rates, and environmental stability, warming and melting are expected to alter viral diversity, virus-host associations, and infection strategies. Yet, to our knowledge, no experimental study has directly examined how warming and melt-associated freshening affect DNA and RNA viral communities, viral activity, phage infection strategies, and linked host functional responses within Antarctic sea ice.

Controlled environmental-change studies in other aquatic systems show that viruses can respond strongly, but often nonlinearly, to temperature, salinity, host physiology, and ecosystem productivity. Culture and microcosm experiments have demonstrated that host growth rate and temperature can affect viral production, infection kinetics, and virus-host outcomes (Demory et al., 2017; Middelboe, 2000). Arctic warming experiments have shown that elevated temperature can shift bacterial, viral, and protistan abundances and alter carbon flow through heterotrophic pathways (Lara et al., 2013). Salinity-gradient experiments and high-altitude lake surveys further indicate that salinity can restructure virus-prokaryote interactions and influence the balance between lytic and lysogenic viral strategies (Combe et al., 2013; Zang et al., 2024).

More broadly, phage infection cycle decisions (lysogenic or lytic) are known to respond to host density, host metabolic state, nutrients, temperature, salinity, oxidative stress, and other environmental pressures, while bacterial antiviral defence systems may modulate the outcome of infection (Knowles et al., 2016; Tesson et al., 2022; M. Zhang et al., 2022). However, most existing studies have focused on planktonic water-column systems, cultured virus-host pairs, bulk viral abundance, or prokaryotic viruses alone. Few have combined metagenomics and metatranscriptomics to compare DNA and RNA viruses, infer virus-host associations, examine phage infection strategies, and link viral responses to host stress, metabolism, and antiviral defence in a physically structured ice habitat.

Here, we used an ex situ temperature-incubation experiment with Antarctic land-fast sea ice from McMurdo Sound to examine how climate-relevant warming and melt-associated freshening may reorganize viral ecology and virus-host interactions within the sea-ice microbial habitat. Ice cores were incubated under three treatments: an in situ temperature control, a moderate-warming treatment of +1.5°C, and an extreme-warming treatment of +4°C. By integrating metagenomic and metatranscriptomic sequencing, we identified DNA and RNA viral operational taxonomic units (vOTUs), characterized viral community composition and diversity, predicted candidate virus-host associations, inferred bacteriophage lifestyles (temperate or virulent) and infection cycles (lysogenic or lytic), and examined phage gene expression alongside *Gammaproteobacteria*-associated antiviral defence, stress-response, and metabolic gene activity. By linking viral diversity, predicted host range, phage lifestyle and infection cycle, viral transcription, and host functional activity, this study provides a process-oriented framework for understanding how climate-driven sea-ice habitat transformation may reshape viral-mediated microbial dynamics in Antarctic sea-ice ecosystems.

## Methods

### Ex situ temperature-incubation experiment

An ex-situ temperature-incubation experiment was conducted at McMurdo Sound (77.85° S, 166.63° E) between November and December 2023 (Fig. 1a). Land-fast ice cores were collected using a Mark V SIPRE corer (Kovacs, USA), and the bottom 40 cm section of each core was used for subsequent incubations. Ice cores were incubated for 3 days in a custom-built ice-core tank under three temperature treatments: an ambient control (approximately −1.7°C), moderate warming of +1.5°C relative to the control, representing the projected local temperature increase by 2100 under the CMCC-ESM2 SSP1-2.6 scenario, and extreme warming of +4°C. Before incubation, seawater was pumped from beneath the fast ice, passed through a 10 µm filter and used to fill the tank. Temperature was controlled using a recirculating glycol chiller that continuously circulated temperature-controlled glycol through the outer compartments of the tank (Fig. 1b), providing stable, indirect cooling around each incubation chamber without direct contact between the glycol and the ice cores. In the warming treatments, additional heating was supplied by three submersible aquarium heaters. Heating and cooling were regulated using a thermostatic controller. Each incubation was conducted independently.

**Figure 1.**
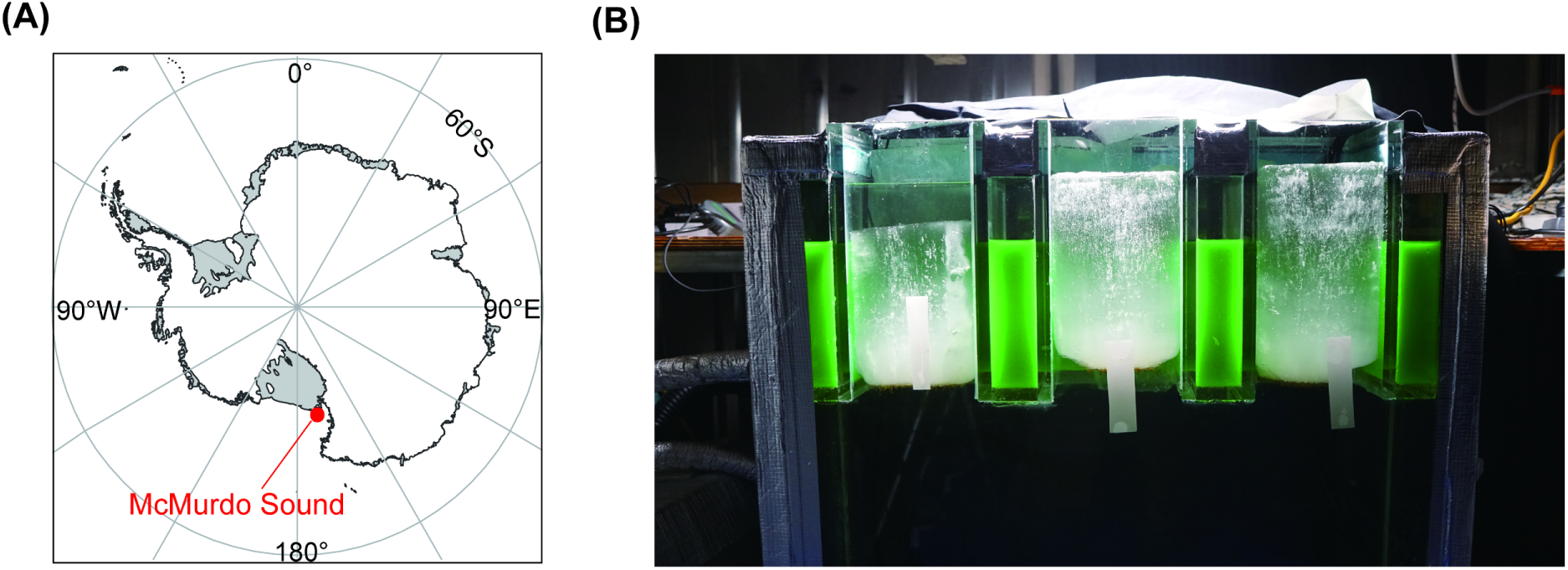
Study location and ex situ temperature-incubation experiment at McMurdo Sound, Antarctica. (A) Map of Antarctica showing the location of McMurdo Sound, where land-fast ice cores were collected and used for the ex situ temperature-incubation experiment in November–December 2023. The basemap of the Antarctic is from Australian Antarctic Division. (B) Custom ice-core incubation tank used to maintain and manipulate sea ice temperature. Temperature was regulated by a recirculating glycol chiller that continuously circulated temperature-controlled coolant through the outer compartments surrounding the incubation chambers.

Following incubation, remaining ice cores were melted over 1-2 h in three times their volume of 0.2 µm-filtered seawater to minimise osmotic shock (Ryan et al., 2004). The resulting meltwater, and/or incubation water from treatments in which no ice remained, was sequentially filtered through a 20 µm mesh and then through 0.2 µm pore-size polycarbonate membrane filters (Millipore, GTTP14250) using a peristaltic pump. Approximately 5L was filtered for each sample. Filters collected for metagenomic analysis were immediately flash-frozen in liquid nitrogen, transferred to 2 mL cryovials and stored at −80°C. Filters collected for metatranscriptomic analysis were immersed in RNAlater (Invitrogen, AM7020) before storage at −80°C. All filters were stored for approximately one year before DNA and RNA extraction.

### Metagenomic and metatranscriptomic sequencing

DNA and RNA were extracted from 0.2 μm filter membranes by Novogene Bioinformatics Technology Co., Ltd. (Beijing, China). DNA samples showed high quality and were used for metagenomic library preparation. For each sample, 0.2 μg of genomic DNA was sheared by sonication to generate fragments of approximately 350 bp. Fragmented DNA was end-repaired, A-tailed, ligated to sequencing adapters, and PCR-amplified. Amplified libraries were purified using AMPure XP beads and assessed for fragment-size distribution and concentration using an Agilent 5400 system and quantitative PCR. Qualified libraries were circularised, amplified to generate DNA nanoballs, and sequenced on the DNBSEQ-T7 platform. Approximately 50 Gb of metagenomic data were generated for each sample.

Total RNA was extracted from the same 0.2 μm filter membranes. Because RNA yield was low in all our samples, metatranscriptomic libraries were constructed using a low-input library preparation approach. Ribosomal RNA of both prokaryotic and eukaryotic origin was depleted before the remaining RNA was fragmented to approximately 250–300 bp and reverse-transcribed to double-stranded cDNA. The cDNA fragments were end-repaired, A-tailed, ligated to sequencing adapters, size-selected, and PCR-amplified. Library concentration and fragment-size distribution were evaluated using Qubit fluorometry, real-time PCR, and a Bioanalyzer. Qualified libraries were circularised, converted into DNA nanoballs by rolling-circle amplification, and sequenced on the DNBSEQ-T7 platform. Approximately 50 Gb of metatranscriptomic data were generated for each sample.

### DNA and RNA virus identification, filtering, and quality assessment

For the DNA virus identification pipeline, raw metagenomic sequencing reads were first quality-filtered using fastp (version 1.0; default parameters) (S. Chen, 2025), followed by assembly with MEGAHIT (version 1.2.9; default parameters) (Li et al., 2015). Viral contigs were identified from all assembled contigs (≥5 kb) using both geNomad (version 1.12.0; reference database v1.9) (Camargo et al., 2024) and VirSorter2 (version 2.2.4) (Guo et al., 2021). To ensure high-confidence viral identification, stringent filtering criteria were applied for each tool: (i) for geNomad, the “conservative” preset was used (minimum score ≥0.8, minimum viral hallmarks ≥1, and maximum USCGs ≤2); and (ii) for VirSorter2, only “high-confidence-only” predictions were retained (score ≥0.9, or score ≥0.7 with ≥1 hallmark gene). Viral contigs identified by either geNomad or VirSorter2 were subsequently assessed using CheckV (version 1.5; “end-to-end” mode with default settings) (Nayfach et al., 2021) to further remove false positives and identify proviral regions. Contigs meeting either of the following CheckV criteria were retained as final viral sequences: (i) viral genes >0; or (ii) viral genes =0 and host genes =0. Host-associated regions in provirus contigs were trimmed. The resulting viral contigs were clustered into vOTUs using the “vOTU grouping” module in PhaBOX2 (Shang et al., 2026), applying a threshold of 95% average nucleotide identity (ANI) across ≥85% of the shorter sequence length. Shared and unique vOTUs among temperature treatments were identified using the same “vOTU grouping” module and visualized using Venn diagrams for both DNA and RNA viruses.

VirID (version 2.0.3) was employed for RNA virus identification (Yang et al., 2024). It provides an integrated pipeline for RNA virus discovery and characterization from metatranscriptomic data. Briefly, VirID utilizes a comprehensive RNA-dependent RNA polymerase (RdRP) database to identify RNA viruses and perform associated phylogenetic analyses. Raw metatranscriptomic sequencing reads were used as input, and the outputs included identified RNA viral contigs (.fasta), phylogenetic trees (.nwk), and associated annotation files. In this study, the “end-to-end” mode with the “keep_dup” parameter was used for RNA virus identification and taxonomic assignment. Although the original VirID workflow employs the NCBI-NT-no-viruses database to remove host contamination from viral contigs, the prokaryotic and eukaryotic contigs assembled from the same metagenomes (described below) were used instead because of server storage limitations. Due to this modification, the “main_taxon.py” script in VirID was slightly adjusted to enable correct classification of sequences assigned as “unclassified viruses kingdom”. Identified RNA viral contigs ≥1 kb from all treatments were subsequently clustered into vOTUs using the same criteria applied for DNA viruses.

### DNA and RNA virus taxonomic classification and virus abundance

For DNA viruses, taxonomic assignment was performed using geNomad (version 1.12.0; reference database v1.9) and VITAP (version 1.7; database DB_VMR-MSL_v40) (Zheng et al., 2025). geNomad was run using the “relaxed” preset for vOTU taxonomic classification, and VITAP was run with default parameters. The taxonomic assignments generated by geNomad and VITAP were highly consistent across the vOTU dataset, with no conflicting classifications observed, although some viruses could only be annotated by one of the two tools. To assess changes in DNA virus community composition across temperature treatments, vOTU relative abundance was estimated as transcripts per million (TPM) using CoverM (version 0.7.0; coverm contig ––min-read-percent-identity 95 ––min-read-aligned-percent 80) (Aroney et al., 2025). Stacked bar plots illustrating viral community composition across treatments were generated in RStudio (version 2026.4.0.526). The Shannon diversity index was also calculated to evaluate differences in alpha diversity among treatments.

For RNA viruses, taxonomic assignment was conducted using geNomad, VITAP, and VirID. The geNomad and VITAP workflows applied to RNA viruses were identical to those used for DNA viruses. For VirID, taxonomic assignment was generated using the “end-to-end” mode. Some inconsistencies in RNA virus annotations were observed among the three software packages; therefore, taxonomic classifications supported by at least two tools were retained as the final assignments. Relative abundance of RNA virus vOTUs was calculated using the same approach as for DNA viruses. The input reads were quality-controlled and rRNA-filtered metatranscriptomic sequencing reads (.fastq), obtained from the intermediate output files generated by VirID. Shannon diversity indices for RNA virus communities were also calculated, and all associated visualizations were generated in RStudio.

### Phylogenetic analysis of representative DNA and RNA viruses

For dsDNA bacteriophages, high-confidence vOTUs were selected for phylogenetic analysis based on the following criteria: CheckV completeness >70%, contig length >15 kb, and number of viral genes >10. Phylogenetic analysis was conducted using ViPTree, which constructs viral proteomic trees based on whole-genome similarities among viruses (Nishimura et al., 2017). The input fasta files included both the selected high-confidence vOTUs and several reference viral genomes retrieved from NCBI Virus through BLAST searches against the vOTU sequences. ViPTree was run using the built-in dsDNA viral reference dataset with the “prokaryote” host category selected. The resulting phylogenetic tree was subsequently trimmed to generate a subtree containing only the vOTUs identified in this study and their closest related reference viruses. For RNA viruses, all vOTU sequences (.fasta) were analyzed using the “phylogenetic_analysis” module in VirID with default parameters to construct RNA virus phylogenetic trees (.nwk). All built phylogenetic trees were visualized and refined in iTOL (Letunic & Bork, 2024) and Adobe Illustrator.

For NCVs (formerly NCLDVs), both the NCV vOTUs identified by geNomad and VITAP, together with reference NCV genomes downloaded from NCBI according to ICTV taxonomy, were included for phylogenetic analysis. First, NCV marker genes were identified using ncldv_markersearch (Moniruzzaman et al., 2020). Phylogenetic trees for each marker gene were then constructed using a slightly modified version of NuPhylo (https://github.com/BenMinch/NuPhylo). In the modified workflow, the NuPhylo.py script was edited to incorporate MUSCLE version 5.3 (Edgar, 2022) for sequence alignment and IQ-TREE version 2.4 (Minh et al., 2020) for phylogenetic tree construction. Subsequently, a species tree for NCVs was inferred using Weighted ASTRAL within ASTER (C. Zhang et al., 2025), which integrates multiple gene trees to reconstruct a consensus species phylogeny. The resulting NCV species tree was then trimmed to retain only the clades containing NCV vOTUs identified in this study. For NCV taxonomic assignment, classifications supported by phylogenetic analysis were prioritized over those generated by geNomad or VITAP when conflicting assignments occurred.

### Prediction of virus–host associations

For DNA bacteriophages, host taxonomy was primarily predicted using iPHoP (version 1.4.1; database “iPHoP_db_Jun25_rw”) (Roux et al., 2023). iPHoP was run twice: firstly using the built-in database; and secondly using a custom-curated database incorporating prokaryotic metagenome-assembled genomes (MAGs) recovered from our sea ice metagenomes. Prokaryotic MAGs were generated through the following workflow: (i) contig binning using a modified version of MetaWRAP version 1.3.2, integrating MaxBin2 version 2.2.7, MetaBAT2 version 2.17, and CONCOCT version 1.1.0 with the parameter “––maxbin2 ––metabat2 ––concoct ––universal” (Uritskiy et al., 2018); (ii) refinement of assembled bins using the “bin_refinement” module in MetaWRAP, retaining bins with >50% completeness and <10% contamination (–c 50 –x 10); (iii) removal of viral contaminant contigs identified by geNomad under default settings, while proviral regions were retained; and (iv) further quality filtering using CheckM2 version 1.1.0, retaining bins with >50% completeness and <10% contamination (Chklovski et al., 2023). Genus-level host predictions were obtained from the iPHoP output file “Host_prediction_to_genus_m90”, whereas phylum-, class-, and order-level predictions were extracted from “All_combined_scores” using a false discovery rate (FDR) threshold of <0.2. Results from the two iPHoP runs were combined, and when conflicting predictions occurred, the assignment with the lower FDR was retained. Because iPHoP reports host taxonomy based on the GTDB taxonomy framework, GTDB classifications were converted to NCBI taxonomy using TaxonKit version 0.18.0 (Shen & Ren, 2021). In addition, CHERRY within PhaBOX2 was run under default settings to supplement host predictions at the phylum, class, and order levels (Shang et al., 2026; Shang & Sun, 2022).

For NCV host prediction, the family– and order-level taxonomy of each NCV was first determined based on software annotations and phylogenetic analyses. Host inference was subsequently performed according to the known hosts of viruses within the same viral family or order, as reported in previous studies or the ICTV VMR MSL41 dataset (Lefkowitz et al., 2026). For RNA viruses, host prediction was performed using a combination of taxonomy-based, phylogeny-based, and machine learning-based approaches, including: (i) inference from the known hosts of viruses within the same viral family according to the ICTV VMR MSL41 dataset; (ii) host prediction using RNAVirHost, a machine learning-based tool for RNA virus host prediction (G. Chen et al., 2024); (iii) host prediction using CHERRY under default settings, which supports prediction of both prokaryotic and eukaryotic hosts; and (iv) phylogeny-based host inference using the “phylogenetic_analysis” module in VirID. RNA virus hosts were assigned according to the following criteria. First, the known host of a viral family was adopted when the “Host source” field in the ICTV VMR MSL41 dataset indicated a single dominant host type, excluding broad environmental categories such as soil, freshwater, or marine. Second, host predictions generated by RNAVirHost were accepted when the “evidence” field was classified as “assign” or “pred_high_confidence”. Finally, “pred_low_confidence” predictions from RNAVirHost were retained only when the same host assignment was independently supported by either CHERRY or VirID.

Microbial community compositions, including both prokaryotic and eukaryotic communities, were characterized using the Kraken2 software suite (Lu et al., 2022; Wood et al., 2019) and phyloFlash (Gruber-Vodicka et al., 2020). For the Kraken-based approach, Kraken2 version 2.17.1 was first run with default parameters using the PlusPF database (version 2024-01-12) to assign taxonomy to sequencing reads and estimate taxon-specific read counts. Subsequently, Bracken version 3.1 was performed under default settings at the phylum, class, and order levels to refine abundance estimates generated by Kraken2. For the phyloFlash-based approach, phyloFlash version 3.4.2 with the SILVA 138.1 database was used to reconstruct and classify 16S and 18S rRNA gene reads from sequencing data for microbial community profiling. Reads assigned to plastid 16S rRNA genes were removed prior to downstream analyses. For both approaches, prokaryotic community composition was estimated using all classified bacterial and archaeal reads, with relative abundance calculated as the proportion of reads assigned to each taxon relative to the total classified prokaryotic reads. For eukaryotic community composition, reads assigned to metazoans were excluded, and the remaining eukaryotic reads were used for relative abundance estimation.

### Lifestyle predictions of bacteriophages

The lifestyles of bacteriophage vOTUs were inferred as temperate or virulent using a combination of prophage detection, lysogeny-associated marker genes, and lifestyle prediction tools. Here, “temperate” and “virulent” refer to inferred phage lifestyle potential, whereas “lysogenic” and “lytic” refer to infection cycles or states. Temperate phages have the potential to establish lysogeny, in which the viral genome is maintained as a prophage or stable episome within the host, but they may also enter a lytic cycle following induction. In contrast, virulent phages are generally associated with obligately lytic replication, involving viral replication, particle production, and host cell lysis. First, vOTUs identified as proviruses by CheckV were classified as temperate phages. In addition, vOTUs encoding high-confidence lysogeny-associated marker genes, such as integrases or excisionases, were also assigned to the temperate category. For the remaining vOTUs, lifestyle prediction was performed using three independent tools: PhaTYP (Shang et al., 2023), ProkBERT PhaStyle v0.1 (Juhász et al., 2025), and DeePhage v1.0 (Wu et al., 2021). Predictions with confidence scores ≥0.7 were retained, and a consensus lifestyle assignment was accepted when supported by at least two of the three prediction tools.

### Phage gene annotation and gene expression analysis

Phage gene prediction and functional annotation were performed using Pharokka v1.9.1 (Bouras et al., 2023), Phold v1.2.2 (Bouras et al., 2026), and Phynteny v0.1.3 (Grigson et al., 2025) through the authors’ Google Colab workflow. Gene prediction was first conducted with Pharokka using prodigal-gv as the gene caller, together with the –m and ––meta_hmm options. Phold and Phynteny were subsequently run using default parameters. Functional annotations generated by both Pharokka and Phold were retained and integrated. Based on these annotations, phage genes were assigned to nine functional categories: head and packaging, tail, lysis, integration and excision, connector, DNA/RNA/nucleotide metabolism, transcriptional regulation, moron/auxiliary metabolic genes/host takeover, and others. Genes that remained unannotated after Pharokka and Phold analyses were further examined using Phynteny. Given the fragmented nature of metagenome-derived viral contigs, only high-confidence Phynteny annotations (prediction score ≥0.8) were retained.

Phage gene expression levels across temperature treatments were quantified using Salmon v1.10.3 (Patro et al., 2017). Raw metatranscriptomic reads were first quality filtered using fastp v1.0 with default parameters, and rRNA reads were subsequently identified and removed using SortMeRNA v4.3.7 (Kopylova et al., 2012) with default settings and the reference database smr_v4.3_default_db.fasta. For Salmon analysis, phage gene nucleotide sequences (.ffn) predicted by prodigal-gv were first used to construct a Salmon index with parameters –k 31 and ––keepDuplicates. Quantification was subsequently performed using the processed metatranscriptomic reads and the generated index with parameters –l A, ––validateMappings, and ––meta. The resulting gene-level TPM values were used as estimates of phage gene expression. To assess the reliability of expression estimates, read coverage patterns were further inspected by mapping metatranscriptomic reads back to the corresponding vOTU contigs.

### Analyses of prokaryotic antiviral defence, stress-response, and metabolic genes

Prokaryotic antiviral defence genes were identified from the metagenomic assemblies using Defence Finder (Tesson et al., 2022). First, putative prokaryotic contigs were extracted from the full metagenomic assemblies using DeepMicroClass v1.0.3 with default parameters (Hou et al., 2024), and contigs classified as either “prokaryote” or “plasmid” were retained. To further remove potential non-prokaryotic contamination, these contigs were filtered with Tiara v1.0.3 (minimum contig length = 1000 bp) to exclude contigs predicted as eukaryotic, organellar, or viral (Karlicki et al., 2022). The remaining contigs were then taxonomically classified using Kraken2 with default parameters, and contigs assigned to eukaryotes or viruses were discarded. The resulting contig set was used as the final prokaryotic contig dataset. Protein-coding genes on the final prokaryotic contigs were predicted using Prodigal v2.6.3 in metagenomic mode (-meta) (Hyatt et al., 2010). The predicted protein sequences were analysed with Defence Finder v2.0.1 (––db-type gembase) to identify antiviral defence genes.

The same protein set generated by Prodigal was also annotated using eggNOG-mapper v2.1.8 with database v5.0.2 and default parameters (Cantalapiedra et al., 2021). Only annotations with an e-value ≤ 1 × 10⁻⁵ and an informative gene or protein name (e.g. *dnaK*) were retained for downstream functional analyses. Stress-response genes were classified into six functional categories based on gene identity: protein quality control (*dnaK, dnaJ, grpE, groEL, groES, groL, groS, htpG, clpB, clpP, clpX, lon, hslU, hslV, ftsH, ibpA, ibpB, hspQ, hrcA*); oxidative stress response (*sodA, sodB, sodC, katG, katE, ahpC, ahpD, ahpF, tpx, bcp, trxA, trxB, gor, grxA, grxB, grxC, msrA, msrB, oxyR, soxR, soxS, perR, dps*); DNA damage/SOS response (*recA, lexA, uvrA, uvrB, uvrC, uvrD, ruvA, ruvB, ruvC, recN, recF, recO, recR, dinB, umuC, umuD, radA, mfd, mutS, mutL, mutM, mutY, phrB*); osmotic/ion-homeostasis response (*proV, proW, proX, proP, betA, betB, betI, betT, otsA, otsB, treS, treY, treZ, opuA, opuB, opuC, opuD, ectA, ectB, ectC, ectD, kdpA, kdpB, kdpC, kdpD, kdpE, trkA, trkH, kup, nhaA, nhaB, aqpZ, osmC, osmE, osmF, osmY*); envelope/membrane stress response (*rpoE, rseA, rseB, rseC, degP, surA, skp, spy, cpxA, cpxR, baeS, baeR, pspA, pspB, pspC, pspD, pspE, pspF, pspG, envZ, ompR*); and general stress response (*rpoS, uspA, uspB, uspC, uspD, uspE, uspF, uspG, cspA, cspB, cspC, cspD, cspE, relA, spoT, dksA, sigB*).

KEGG Orthology and KEGG pathway annotations generated by eggNOG-mapper were used to identify metabolic genes on the curated prokaryotic contigs. Only genes assigned to the KEGG functional category “Metabolism” were retained for downstream analyses. For the purposes of this study, selected metabolic pathways were further grouped into three functional categories: organic-substrate processing, central carbon metabolism, and respiratory energy generation. Organic-substrate processing included, but was not limited to, pathways involved in the utilisation of carbohydrate-, amino acid-, and lipid-derived substrates, such as fructose and mannose metabolism, pentose and glucuronate interconversions, valine, leucine and isoleucine degradation, and fatty acid degradation. Central carbon metabolism included pathways involved in carbon flux and energy-yielding intermediate metabolism, such as glycolysis/gluconeogenesis, the pentose phosphate pathway, pyruvate metabolism, the citrate cycle, and glyoxylate and dicarboxylate metabolism. Respiratory energy generation included oxidative phosphorylation pathway.

The relative abundance and transcriptional expression of defence, stress-response, and metabolic genes were estimated as DNA RPKM and RNA RPKM, respectively, using CoverM v0.7.0 (coverm contig –m count rpkm ––min-read-percent-identity 95 ––min-read-aligned-percent 80 ––contig-end-exclusion 0). Individual gene activity was calculated as RNA RPKM divided by DNA RPKM. For defence systems, stress-response categories, metabolic pathways, activity was calculated as the summed RNA RPKM divided by the summed DNA RPKM across all constituent genes. Genes assigned to multiple KEGG pathways were included in each relevant pathway-specific calculation. Defence and stress-response analyses here focused on *Gammaproteobacteria*-associated genes. Activity patterns of selected defence systems and stress-response genes across treatments were visualised as heatmaps using row-scaled Z-scores of log₂-transformed activity values, calculated as log₂(activity + 0.01). Taxon-specific metabolic pathway activity in *Gammaproteobacteria* and *Flavobacteriia* was visualised using connected-dot plots showing pathway-level RNA/DNA activity across treatments.

## Results

### Diversity and community composition of DNA and RNA viruses across temperature treatments

A total of 235 DNA virus vOTUs (>5 kb) were identified from the sea ice metagenomes. Based on CheckV quality assessment, most vOTUs were classified as low quality (i.e., genome completeness <50%) (Supplementary Fig. 1). The predominance of low-completeness vOTUs may reflect the limitations of short-read next-generation sequencing in recovering complete viral genomes, or alternatively, the current limitations of CheckV in accurately estimating genome completeness for poorly characterized environmental viruses, such as those associated with sea ice ecosystems. Among the treatments, 109 vOTUs were identified in the control, 128 in the +1.5°C treatment, and 39 in the +4°C treatment (Fig. 2c). The control and +1.5°C treatments shared 35 vOTUs, whereas the +4°C treatment shared only four and three vOTUs with the control and +1.5°C treatments, respectively. Shannon diversity analysis indicated that DNA viral alpha diversity decreased with increasing temperature and decreasing salinity, with the highest diversity observed in the control treatment (4.1) and the lowest in the +4°C treatment (2.8) (Fig. 2d).

**Figure 2.**
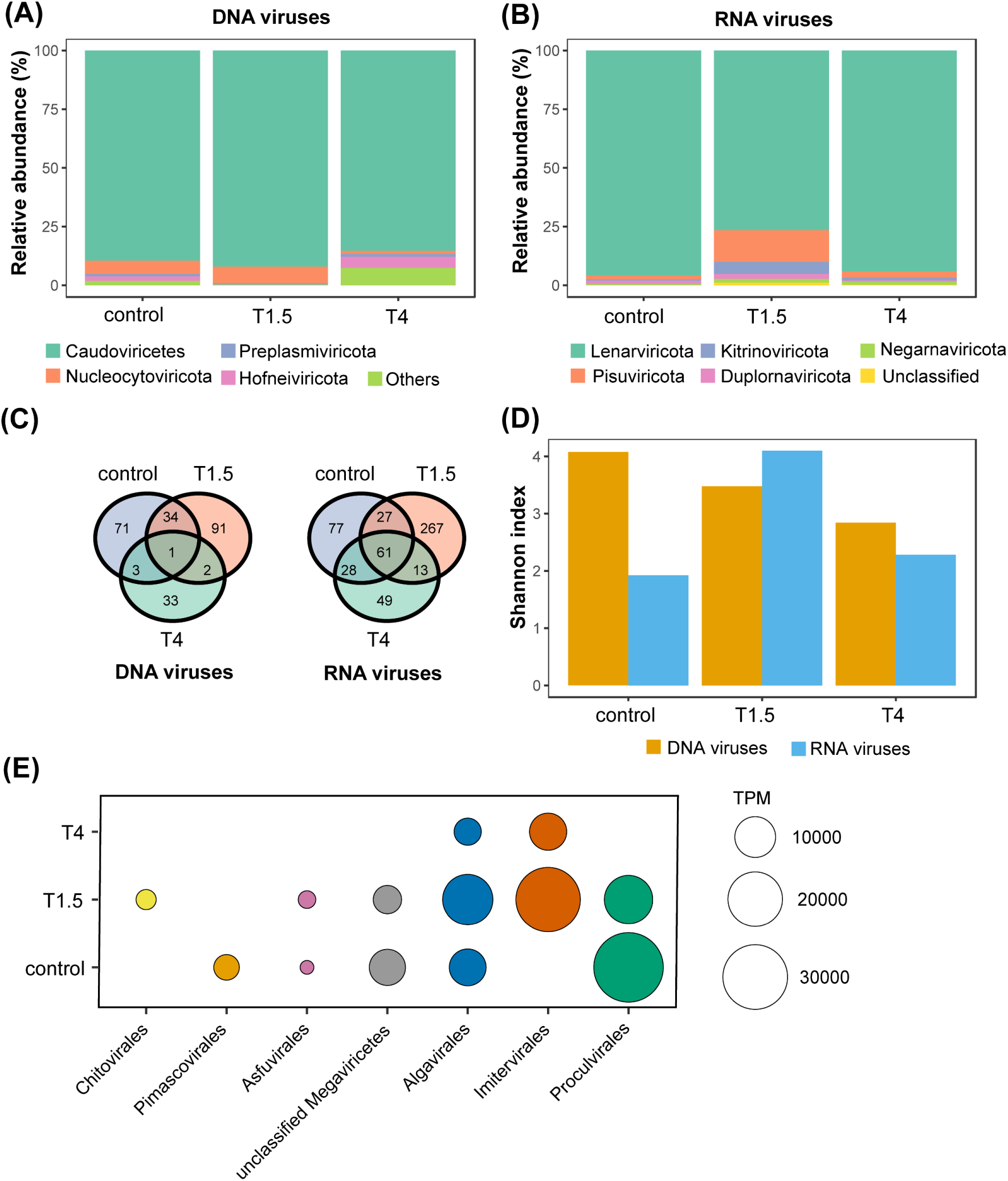
Composition, diversity, and overlap of DNA and RNA viral communities under temperature treatments. (A) Relative abundance of DNA viral taxa (length≥5kb) across experimental treatments (control, +1.5°C, and +4°C). Viral community composition is shown at the class/order level. Relative abundance is calculated from TPM (transcript per million). (B) Relative abundance of RNA viral taxa (length≥1kb) across the same experimental treatments. Viral community composition is shown at the phylum level and relative abundance is calculated from TPM. (C) Shared and unique vOTUs across temperature treatments for DNA (left panel) and RNA (right panel) viruses. vOTUs are clustered based on 95% average nucleotide identity (ANI) across≥85% of the shorter alignment sequence. (D) Alpha diversity (Shannon index) of DNA and RNA viral communities under different temperature treatments. (E) Relative abundance of NCVs (length≥5kb) across different temperature treatments. Bubble size represents the relative abundance of each NCV order/class, estimated as TPM.

Taxonomic annotation using geNomad and VITAP found that tailed dsDNA bacteriophages belonging to the class *Caudoviricetes* dominated the DNA viral communities, accounting for more than 85% of the total relative abundance across all treatments (Fig. 2a). Notably, one *Caudoviricetes* vOTU, designated G2vOTU212, exhibited particularly high relative abundance under both the +1.5°C treatment (36.2%) and the +4°C treatment (31.5%). G2vOTU212 possesses a complete genome of 37,706 nt and appears to exhibit a temperate lifestyle, as genes associated with integration and excision were identified within its genome (Supplementary Fig. 2). Based on phylogenetic inference and host prediction using iPHoP, this virus is predicted to infect hosts within the phylum *Pseudomonadota*, class *Gammaproteobacteria*, and order *Oceanospirillales* (Supplementary Fig. 3). However, despite analyses using geNomad, VITAP, and phylogenetic reconstruction, this virus could only be confidently classified at the class level (*Caudoviricetes*), while its order-, family-, and genus-level taxonomy remain unresolved. In addition to *Caudoviricetes*, ssDNA filamentous bacteriophage vOTUs assigned to *Inoviridae* (*Hofneiviricota*; *Faserviricetes*; *Tubulavirales*), likely belonging to the genus *Inovirus*, were detected across all treatments and showed higher relative abundance in the +4°C treatment (5.7%). Virophages affiliated with *Priklausovirales* (*Virophaviricetes*; *Preplasmiviricota*) were also identified, but at consistently low relative abundance (∼1%) across all samples.

NCVs were the most abundant eukaryotic DNA viruses, contributing 5.7%, 7.1% and 1.2% of the viral community in the control, +1.5°C and +4°C treatments, respectively (Fig. 2a). In the control, NCVs affiliated with *Proculvirales* were dominant, whereas the +1.5°C treatment showed increased abundance of *Imitervirales* and *Algavirales* compared with the control (Fig. 2e). Phylogenetic analysis further indicated that most *Imitervirales* vOTUs belonged to the family *Mesomimiviridae* (Supplementary Fig. 4). In contrast, *Algavirales* were not recovered in the phylogenetic reconstruction and were only annotated by geNomad, with all assigned to the family *Phycodnaviridae*. Notably, several vOTUs classified as *Proculvirales* or *Imitervirales* in phylogenetic analysis were assigned to *Algavirales* by geNomad, highlighting inconsistencies in NCV taxonomic annotation in extreme environments.

For RNA viruses, 522 vOTUs (>1 kb) were identified from the sea ice metatranscriptomes. The genome completeness of RNA viruses in our samples (median completeness >50%) was substantially higher than that of DNA viruses (Supplementary Fig. 1). This difference is likely due to the RNA virus identification strategy being based on the presence of RdRP genes, whose detection can greatly improve genome completeness estimation during CheckV assessment. Similar to the DNA viruses, the +1.5°C treatment contained the highest number of vOTUs (368), followed by the control (193) and +4°C treatment (151) (Fig. 2c). However, RNA viruses exhibited substantially greater overlap between treatments, with 61 shared vOTUs detected across all three treatments, compared with only one shared DNA virus vOTU. Furthermore, unlike the DNA viral community, RNA viral alpha diversity peaked in the +1.5°C treatment (Shannon index = 4.1), whereas the control and +4°C treatments showed lower diversity values of 1.9 and 2.3, respectively (Fig. 2d).

Taxonomic annotation based on geNomad, VITAP, and VirID showed that the +ssRNA viral phylum *Lenarviricota* dominated the RNA viral communities in all treatments, accounting for more than 75% of the relative abundance (Fig. 2b). Within the phylum *Lenarviricota*, members of the families *Mitoviridae* (and *Mitoviridae*-like viruses) and *Narnaviridae* represented the most abundant vOTUs in our samples (Supplementary Fig. 5). Viruses belonging to the phylum *Pisuviricota* (+ssRNA and dsRNA viruses) were relatively more abundant in the +1.5°C treatment, representing 13.6% of the RNA viral community. Within the phylum *Pisuviricota*, the families *Partitiviridae* and *Marnaviridae* contained the most abundant vOTUs identified in our samples. Additional RNA viral phyla, including *Kitrinoviricota* (+ssRNA), *Negarnaviricota* (−ssRNA), and *Duplornaviricota* (dsRNA), were also identified, with all showing their highest relative abundance in the +1.5°C treatment (Fig. 2b).

### Virus-host interactions across treatments

A total of 139 DNA phage vOTUs were assigned to potential hosts using the host prediction tools iPHoP and CHERRY, including 138 predicted to infect bacteria and one predicted to infect archaea. Most DNA phages were associated with the bacterial classes *Gammaproteobacteria* (primarily the orders *Alteromonadales* and *Oceanospirillales*; n = 61) and *Flavobacteriia* (mainly *Flavobacteriales*; n = 45). Across the three temperature treatments, the relative abundance of *Gammaproteobacteria*-infecting phages increased markedly with warming (8.3% vs. 58.6% vs. 86.2%), whereas *Flavobacteriia*-infecting phages decreased (33.7% vs. 18.0% vs. 0%) (Fig. 3a). Among *Gammaproteobacteria*-infecting phages, *Oceanospirillales*-infecting phages were the most abundant under the +1.5°C and +4°C treatments, while *Alteromonadales*– and *Vibrionales*-infecting phages showed increased abundance under the +4°C treatment relative to the control and +1.5°C treatments (Supplementary Fig. 6). Analysis of the prokaryotic community composition revealed partially consistent host dynamics across treatments. The relative abundance of *Flavobacteriia* increased at +1.5°C compared with the control (56.9% vs. 26.4%), whereas *Gammaproteobacteria* slightly decreased at +1.5°C but increased substantially under the +4°C treatment (33.8% vs. 72.5%) (Fig. 3b). Within *Gammaproteobacteria*, *Oceanospirillales* increased in relative abundance under both warming treatments, whereas *Alteromonadales* decreased at +1.5°C but reached its highest abundance at +4°C (Supplementary Fig. 6).

**Figure 3.**
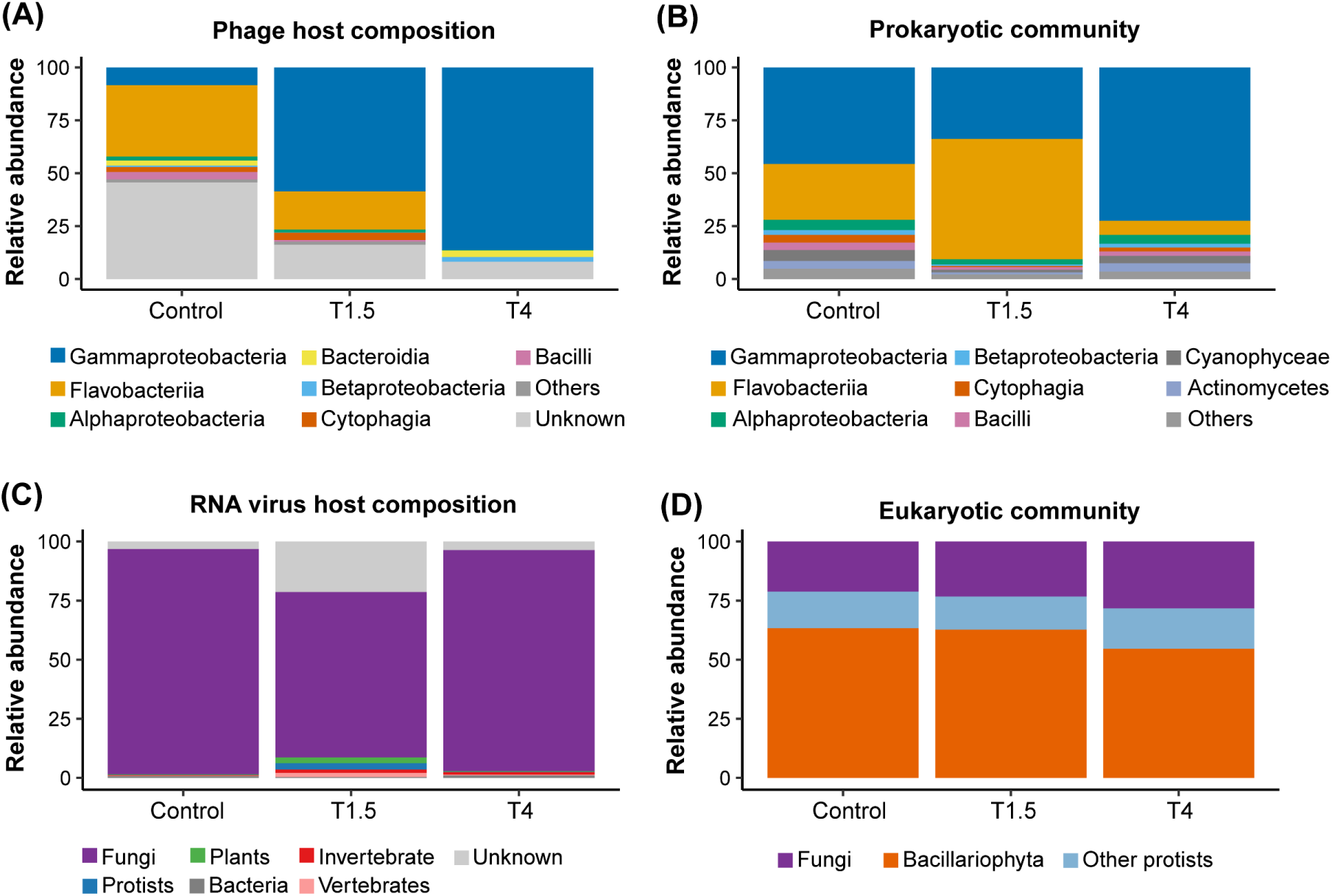
Virus–host associations and microbial community compositions across different temperature treatments. (A) Relative abundance of DNA bacteriophages grouped by predicted host taxonomy at the class level across the control, +1.5°C, and +4°C treatments. Host predictions were primarily conducted using iPHoP and supplemented by CHERRY. Relative abundance was calculated based on TPM values of phage vOTUs. (B) Prokaryotic community compositions across treatments at the class level. Relative abundance was estimated from Kraken2/Bracken taxonomic assignments using classified prokaryotic reads. (C) Relative abundance of RNA viruses grouped by predicted host categories across treatments. RNA virus host predictions were inferred using a combination of ICTV host information, RNAVirHost, CHERRY, and phylogenetic analysis. Relative abundance was calculated based on TPM values of RNA viral vOTUs. (D) Eukaryotic community compositions across treatments. Relative abundance was estimated from Kraken2/Bracken taxonomic assignments after removing metazoan reads.

For RNA viruses, a total of 249 vOTUs were assigned to potential hosts using a combination of host-prediction approaches. *Lenarviricota*, particularly members of the families *Mitoviridae*, including *Mitoviridae*-like viruses, and *Narnaviridae*, dominated the RNA viral community across all three treatments (Fig. 3c). These viral families are generally considered to infect fungi, based on currently recognised host information in the ICTV VMR MSL41 dataset. CHERRY further predicted that several *Mitoviridae* and *Narnaviridae* vOTUs were associated with fungal classes such as *Sordariomycetes*, *Pucciniomycetes*, and *Agaricomycetes*. Consistent with these predictions, these fungal classes were widely detected across the treatment samples, suggesting the potential occurrence of active fungal–RNA virus interactions within the sea-ice communities (Supplementary Fig. 7a,b). However, an increasing number of studies have also reported close associations between microalgae and members of *Mitoviridae* and *Narnaviridae*, raising the possibility that some of these viruses directly infect microalgal hosts (Charon et al., 2021). Given that microalgae, particularly diatoms, dominated the eukaryotic communities in the sea-ice samples (Fig. 3d), some of the detected *Mitoviridae* and *Narnaviridae* vOTUs may therefore have infected diatoms or other microalgae rather than fungi. Nevertheless, because host assignments for these viral groups remain uncertain and their infections are often cryptic, the ecological patterns of these viruses were not interpreted in detailed in this study. Despite the dominance of *Lenarviricota* across all three treatments, *Pisuviricota*, represented mainly by the families *Partitiviridae* and *Marnaviridae*, was relatively more abundant in the +1.5°C treatment (Fig. 3c). *Partitiviridae* vOTUs were assigned to plant hosts by the prediction tools. However, given the absence of terrestrial plants in the sea-ice environment and the previously reported associations between *Partitiviridae* and microalgae, these vOTUs were more plausibly associated with microalgal hosts (Charon et al., 2021). *Marnaviridae* are well-characterised microalgae-infecting viruses, including several viruses known to infect diatoms, according to the ICTV VMR MSL41 dataset. Therefore, the increased relative abundance of *Marnaviridae* in the +1.5°C treatment may indicate enhanced virus–diatom interactions under this treatment conditions.

For NCVs, host prediction was inferred from the known hosts of reference viruses within the same viral family or order. *Proculvirales* was the most abundant of the NCVs in the control treatment (Fig. 2e). To date, members of *Proculvirales* have only been reported from polar environments, including the Arctic, Southern Ocean, and Antarctic regions, suggesting that both these viruses and their hosts may be adapted to polar ecosystems (Gaïa et al., 2023). However, because *Proculvirales* is a recently proposed viral group and all currently available genomes are MAGs, their hosts remain unknown. In contrast, *Imitervirales* and *Algavirales* showed higher relative abundance under the +1.5°C treatment (Fig. 2e). Most *Imitervirales* vOTUs identified in this study were further assigned to the family *Mesomimiviridae*. This family includes the genus *Tethysvirus*, which is known to infect haptophytes such as *Phaeocystis*, *Chrysochromulina*, *Prymnesium*, and *Haptolina* species (Lefkowitz et al., 2026). *Algavirales*, one of the major groups of eukaryotic DNA viruses, is known to infect a wide range of algae, including green algae, brown algae, haptophytes, and picoeukaryotes (Lefkowitz et al., 2026). Consistently, 18S rRNA results identified *Chlorophyta*, *Prymnesiophyceae*, and several other algal groups in the sea ice samples, although their abundances were substantially lower than those of *Bacillariophyta*. The co-occurrence of these algal groups and their corresponding viruses suggests enhanced NCV–algal interactions under the +1.5°C treatment conditions.

### Phage lifestyle and functional activity across treatments

A total of 121 phage vOTUs were assigned to a potential lifestyle, including 55 temperate and 66 virulent phages, based on a combination of prophage detection, lysogeny-associated marker genes, and lifestyle prediction tools. Across the three temperature treatments, the relative abundance of temperate phages increased with temperature, whereas virulent phages showed the opposite trend (Fig. 4a). In the control treatment, *Flavobacteriia*-infecting phages represented the most abundant classified virulent phages (18.6%), while a substantial proportion of virulent phages remained taxonomically unclassified (26.2%) (Fig. 4b). In contrast, *Gammaproteobacteria*-infecting phages dominated the temperate viral community under the +1.5°C and +4°C treatments, contributing 44.4% and 65.6% of total phage abundance, respectively (Fig. 4b). Among these temperate *Gammaproteobacteria*-infecting phages, *Oceanospirillales*-infecting phages were particularly abundant under both warming treatments, whereas *Alteromonadales*-infecting phages reached their highest abundance under the +4°C treatment (Supplementary Fig. 8).

**Figure 4.**
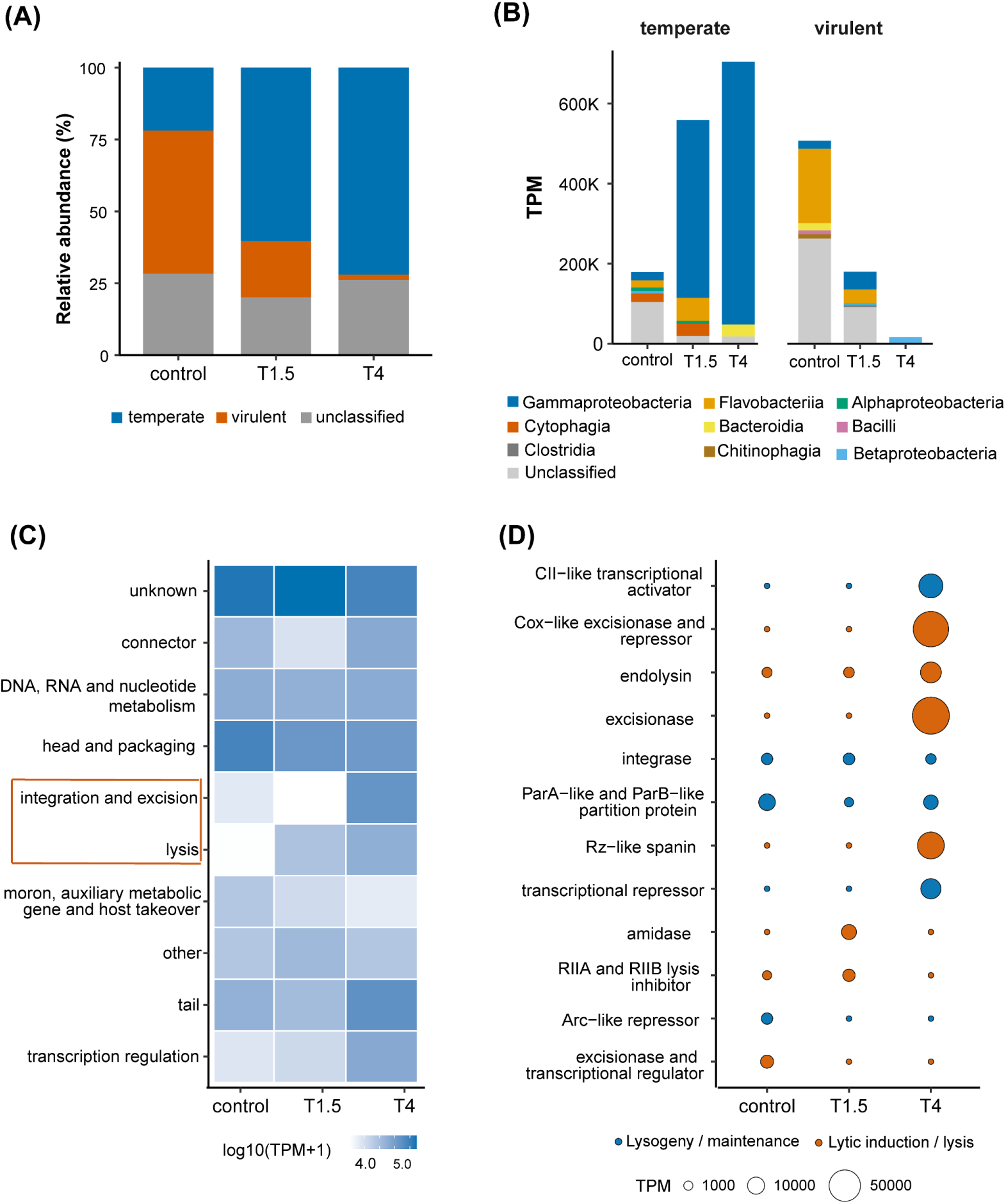
Lifestyle characteristics and functional activity of bacteriophages across temperature treatments. (A) Relative abundance of temperate, virulent, and unclassified bacteriophages in the control, +1.5°C, and +4°C treatments. Phage lifestyles were determined using a combination of CheckV provirus detection, lysogeny-associated marker genes, and consensus predictions from PhaTYP, ProkBERT PhaStyle, and DeePhage. Relative abundance was calculated based on TPM values of phage vOTUs. (B) Predicted host compositions of temperate and virulent bacteriophages across treatments. Host assignments were primarily inferred using iPHoP and supplemented by CHERRY. Values are shown as TPM summed across phage vOTUs assigned to each host taxon. (C) Expression profiles of bacteriophage functional gene categories across treatments. Functional annotations were generated using Pharokka, Phold, and Phynteny, and gene expression levels were estimated from metatranscriptomic data using Salmon. Colors represent log10-transformed TPM values. (D) Expression patterns of key lysogeny– and lysis-associated marker genes across treatments. Marker genes were grouped according to their primary roles in lysogenic maintenance (e.g., integrase, transcriptional repressors, and partition proteins) or lytic induction and host cell lysis (e.g., excisionases, anti-repressors, endolysins, and spanins). Bubble size represents TPM, and colors indicate marker gene categories.

Phage gene expression profiles were further examined by grouping annotated genes into nine functional categories. A large proportion of transcripts could not be assigned to any known functional category, highlighting the current limitations of functional annotation for metagenomic viral genomes from polar environments (Fig. 4c). Among the classified categories, expression of head and packaging genes was highest in the control treatment (26.0%) and decreased under warming conditions (12.6% and 11.7% in the +1.5°C and +4°C treatments, respectively). In contrast, lysis-associated genes exhibited progressively higher expression with increasing temperature, accounting for only 0.3% of transcripts in the control but increasing to 2.7% and 5.4% in the +1.5°C and +4°C treatments, respectively (Fig. 4c). Expression of integration and excision, tail, and transcription regulation genes also peaked under the +4°C treatment, contributing 14.3%, 15.8%, and 6.8% of total transcripts, respectively (Fig. 4c).

Analysis of lysogeny– and lysis-associated marker genes found elevated expression of lysis-related functions, including excisionases, endolysins, and spanins, under the +4°C treatment relative to the control and +1.5°C treatments (Fig. 4d). Three temperate *Gammaproteobacteria*-infecting phages, G3_vOTU353, G3_vOTU256, and G3_vOTU202, contributed the majority of these transcripts. G3_vOTU353 was identified as a provirus by CheckV and expressed both lysogeny-associated genes, including a CII-like transcriptional activator (TPM = 11,937) and a transcriptional repressor (TPM = 7,091), together with a highly expressed Cox-like excisionase/repressor (TPM = 66,894). This transcriptional profile is consistent with a temperate phage undergoing prophage induction or excision under the +4°C treatment. Similarly, G3_vOTU256 expressed lysogeny-associated genes, including a CII-like activator (TPM = 11,771) and transcriptional repressor (TPM = 2,232), alongside a highly expressed excisionase (TPM = 74,087). G3_vOTU202 expressed multiple lysogeny-associated genes, including an integrase (TPM = 974), a ParA-like partition protein (TPM = 1,585), and a transcriptional repressor (TPM = 1,106), while simultaneously exhibiting high expression of lysis-related genes, including Rz-like spanins (TPM = 34,030) and an endolysin (TPM = 10,519). Collectively, these transcriptional patterns suggest enhanced prophage induction and lytic activation of some temperate phages under the +4°C treatment condition.

### Activity of prokaryotic antiviral defence, stress-response and metabolic genes across treatments

A total of 3,649 antiviral defence genes were detected on prokaryotic contigs by using Defence Finder, with most of them assigned to RM systems (n=827), followed by CRISPR-Cas (n=604), Lamassu-Fam (n=126), Septu (n=114) and All_UG (n=107). The relative transcriptional activity (RNA RPKM/ DNA RPKM) of the highly expressed defence genes associated with *Gammaproteobacteria* was analysed here. It is found the activity of several defence systems declined with warming, including RM, CRISPR-Cas, Lamassu-Fam, CBASS, Gabija, All_UG, and dGTPase (Fig. 5a). In contrast, Belisama activity increased from 0.5 in the control to 1.0 and 1.7 in the +1.5°C and +4°C treatments, respectively, whereas Toutatis activity increased from 0.2 in the control to 1.3 in both warming treatments (Fig. 5a).

**Figure 5.**
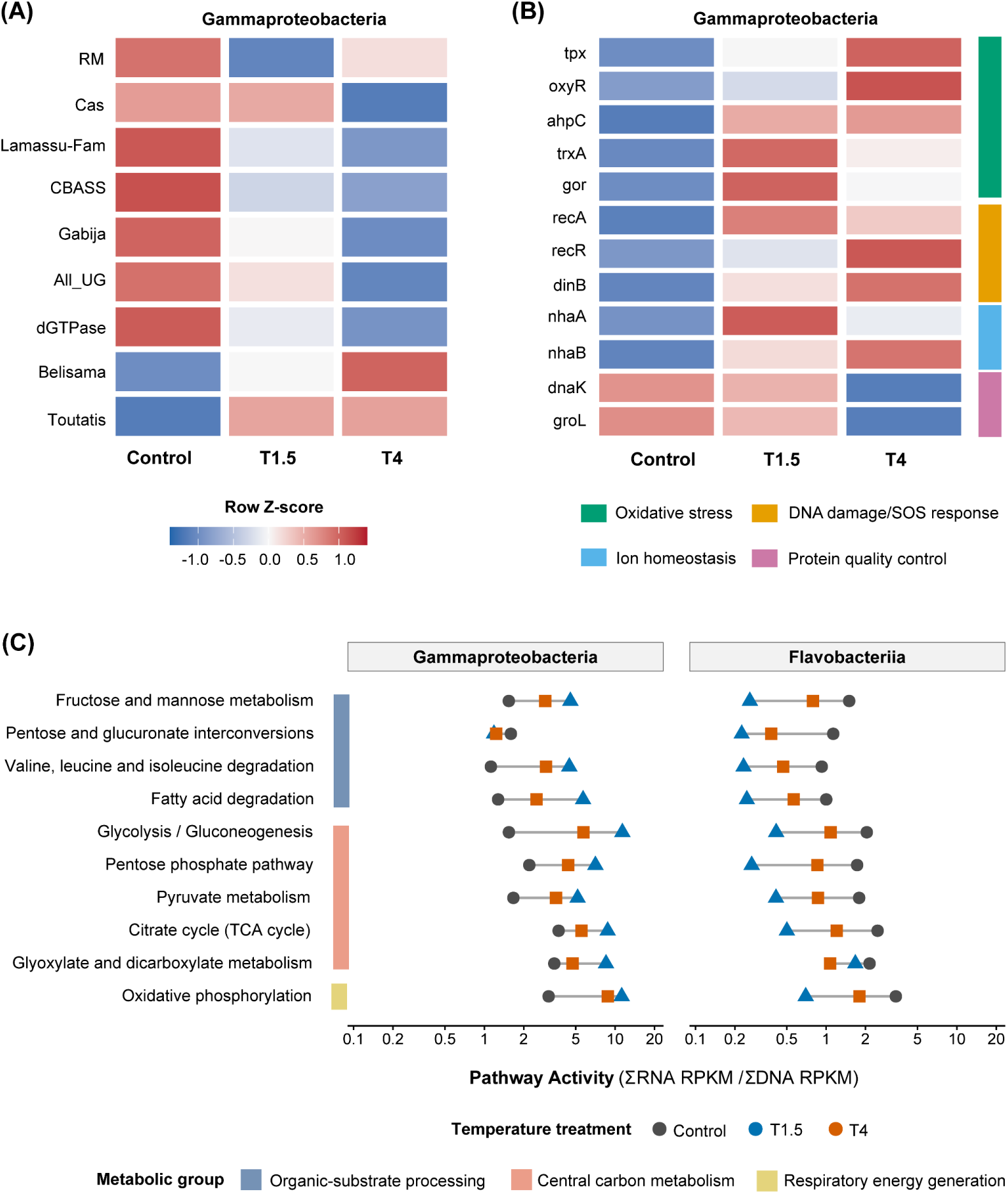
Antiviral defence, stress-response and metabolic activity in *Gammaproteobacteria* and *Flavobacteriia* across temperature treatments. (A) Heatmap showing the relative transcriptional activity of selected antiviral defence systems in *Gammaproteobacteria* across the control, +1.5 °C and +4 °C treatments. Defence genes were identified from metagenomic assemblies using Defence Finder. Defence-system activity was calculated as the summed RNA RPKM divided by the summed DNA RPKM for genes assigned to each defence system. (B) Heatmap showing the relative transcriptional activity of selected Gammaproteobacterial stress-response genes across treatments. Genes were grouped into oxidative stress, DNA repair, ion homeostasis and protein quality control, as indicated by the coloured side strip. For panels A and B, colours represent row-scaled Z-scores of log2-transformed activity values [log2(activity + 0.01)], where blue and red indicate relatively lower and higher activity, respectively, within each row. (C) Connected-dot plots showing the activity of selected KEGG metabolic pathways in *Gammaproteobacteria* and *Flavobacteriia*. Pathways were grouped into organic-substrate processing, central carbon metabolism and respiratory energy generation, indicated by the coloured side strip. Metabolic-pathway activity was calculated as the summed RNA RPKM divided by the summed DNA RPKM of genes assigned to each pathway.

Selected stress-response *Gammaproteobacteria*-associated genes displayed distinct activity patterns across temperature treatments. Genes involved in oxidative stress responses showed marked increases under warming, including *tpx* (1.3, 3.5, and 9.5), *oxyR* (0.5, 0.8, and 2.3), and *ahpC* (37.1, 123.4, and 134.7) in the control, +1.5°C, and +4°C treatments, respectively (Fig. 5b). Genes associated with DNA damage/SOS response also showed elevated activity in the warming treatments. *recA* activity peaked at +1.5°C and remained higher at +4°C than in the control (5.1, 10.5, and 8.7 across the three treatments), while *recR* and *dinB* increased progressively towards +4°C (0.8, 1.2, and 2.2; and 0.2, 0.7, and 1.4, respectively). Activity of the envelope/membrane stress-response category remained broadly similar among treatments (Supplementary Fig. 9). In contrast, ion-homeostasis genes showed enhanced activity under warming: *nhaA* peaked at +1.5°C (1.9, 7.9, and 3.5), whereas *nhaB* reached its highest activity at +4°C (0.5, 2.7, and 6.7). By comparison, protein quality-control genes showed reduced activity with warming. For example, *dnaK* activity declined from 36.7 in the control to 32.5 and 12.7 at +1.5°C and +4°C, respectively, while *groL* decreased from 42.3 to 32.0 and 7.1 across the same treatments (Fig. 5b).

Metabolic genes associated with *Gammaproteobacteria* and *Flavobacteriia* showed contrasting activity patterns across the temperature treatments. Overall metabolic activity, calculated using all metabolic genes, was highest for *Gammaproteobacteria* at +1.5°C (5.3), intermediate at +4°C (3.6), and lowest in the control (1.6). In contrast, overall metabolic activity in *Flavobacteriia* was highest in the control (1.4), intermediate at +4°C (0.8), and lowest at +1.5°C (0.3). Similar contrasting patterns were observed across the three selected metabolic groups, including organic-substrate processing, central carbon metabolism, and respiratory energy generation. Most associated KEGG pathways in *Gammaproteobacteria* showed their highest activity at +1.5°C and lowest activity in the control, whereas most pathways in *Flavobacteriia* showed the opposite pattern, with the highest activity in the control and the lowest activity at +1.5°C (Fig. 5c).

## Discussion

Overall, this study revealed two distinct modes of viral response to warming and melt-associated freshening in Antarctic sea ice. Under the +1.5°C treatment, DNA viral vOTU richness increased relative to the control, mainly because of the increased recovery of NCVs, but alpha diversity declined as several highly abundant vOTUs, particularly the *Caudoviricetes* phage G2_vOTU212, reduced community evenness. In parallel, RNA viruses showed their strongest positive response under +1.5°C, with the highest vOTU richness, alpha diversity, and predicted virus-host associations, suggesting that moderate warming and limited melting may create a transient window for enhanced eukaryotic and putative algal-virus interactions. In contrast, the +4°C treatment was associated with stronger viral community disruption. DNA viruses shifted toward a smaller, more distinct, and less even assemblage dominated by *Gammaproteobacteria*-associated phages, accompanied by increased lysis-related transcription and signatures consistent with lytic activation of temperate phages. RNA viruses also declined from their +1.5°C maximum, with fewer vOTUs, lower diversity, and reduced predicted virus-host associations, possibly reflecting the negative effects of extensive melting and freshening on metabolically active eukaryotic hosts. Together, these patterns suggest that moderate warming may transiently enhance parts of the eukaryotic viral network, whereas stronger warming and melting simplify the viral community and shift viral ecology toward *Gammaproteobacteria*-phage dominance and enhanced lytic activity.

### Shifts in DNA and RNA viral community and virus-host associations across treatments

The DNA viral community showed treatment-specific responses to warming and melt-associated freshening. Under the +1.5°C treatment, the number of DNA viral vOTUs increased relative to the control, but the viral alpha diversity declined. This pattern appeared to be driven largely by an increase in NCV vOTUs together with the emergence of several highly abundant viral populations, particularly the *Caudoviricetes* vOTU G2_vOTU212. Therefore, the +1.5°C treatment may have promoted the detection or enrichment of additional eukaryotic DNA viruses, while simultaneously shifting the overall DNA viral assemblage toward lower evenness through the dominance of a few abundant vOTUs. In contrast, the +4°C treatment showed a much stronger restructuring of the DNA viral community. The number of vOTUs identified in this treatment was substantially lower than in both the control and +1.5°C treatments, and its vOTU composition was markedly distinct. Consistently, DNA viral alpha diversity reached its lowest level under +4°C, indicating a smaller, more distinct, and less even assemblage dominated by a few abundant viruses. This restructuring was likely associated with the combined effects of sea-ice habitat alteration, melt-driven freshening and changes in the bacterial host community.

Intact unmelt sea ice supported the highest DNA viral diversity, consistent with the idea that the structural and physicochemical complexity of sea ice provides heterogeneous microhabitats and ecological niches for diverse microbial communities and their associated viruses (Dawson et al., 2023). As warming and melting progressed, these microhabitats were likely altered or lost, with the strongest effect under +4°C, where extensive sea-ice melt coincided with *Gammaproteobacteria* dominance and may have supported a narrower phage assemblage. In addition, increased lysis-associated phage activity under the +4°C treatment may have further contributed to the highly uneven DNA viral community by favouring a small number of abundant temperate phages that exhibited strong expression of lytic-cycle genes.

The RNA viral community also differed among the three treatments, although its response pattern was distinct from that of the DNA viral community. First, RNA viruses showed substantially greater overlap across treatments, with 61 vOTUs shared among all three treatments, compared with only one shared DNA viral vOTU. This suggests that the RNA viral community was more stable across treatments than its DNA viral counterpart. One possible explanation is that the hosts of RNA viruses were predominantly eukaryotes, including fungi and diatoms, whose community composition remained relatively stable during the short-term incubation. In contrast, most DNA viruses were associated with prokaryotic hosts, which may have responded more rapidly and sensitively to the experimentally induced environmental changes. Second, unlike the DNA viral community, the RNA viral community in the +1.5°C treatment was clearly distinct from those in the control and +4°C treatments. The number of RNA viral vOTUs, viral alpha diversity, and predicted virus–host associations were all highest in the +1.5°C treatment and substantially exceeded those observed in the other two treatments.

These patterns suggest that the +1.5°C treatment supported a greater diversity of RNA viruses and potentially more extensive RNA virus–host interactions. It is hypothesised that the moderate warming and limited sea-ice melting in this treatment created an intermediate-disturbance window for eukaryotic hosts, providing favourable conditions for RNA viral replication and infection. In comparison to the +1.5°C treatment, the number of RNA viral vOTUs, viral alpha diversity, and predicted virus–host associations declined sharply in the +4°C treatment. This reduction may have resulted from extensive sea-ice melting and freshening, which can impose strong osmotic stress on sea-ice eukaryotes, particularly algae, suppressing their activity and growth and potentially causing cell mortality (Torstensson et al., 2019; Yan et al., 2020). As the abundance of metabolically active algal hosts declined, fewer RNA viral lineages may have been able to replicate and produce detectable RNA signals, resulting in the reduced RNA vOTU numbers and virus–host associations observed under the +4°C treatment.

This study explored shifts in phage–host associations across temperature treatments. The relative abundance of *Gammaproteobacteria*-infecting phages increased markedly in the +1.5°C treatment compared with the control. In particular, the temperate phage G2_vOTU212, which was predicted to infect the order *Oceanospirillales*, accounted for most of the abundance of *Gammaproteobacteria*-infecting phages in the +1.5°C treatment, despite showing very low transcriptional activity. In this treatment, the relative abundance of *Gammaproteobacteria* decreased overall, mainly due to a decline in the order *Alteromonadales*, whereas the relative abundance of *Oceanospirillales* increased. At the same time, overall Gammaproteobacterial metabolic activity was enhanced. Together, these observations suggest that *Gammaproteobacteria*-infecting phages, particularly G2_vOTU212, may have adopted a “Piggyback-the-Winner” strategy under the +1.5°C treatment, whereby a temperate phage persists with an abundant and metabolically active host population (i.e., *Oceanospirillales* described here) rather than entering a strongly lytic state (Knowles et al., 2016). Under the +4°C treatment, *Gammaproteobacteria*-infecting phages became dominant and reached their highest relative abundance across the three treatments. This pattern may reflect strong lytic activity and the production of new virions under the +4°C treatment condition. Notably, G3_vOTU202, which was identified as the same phage as G2_vOTU212, showed both high abundance and elevated expression of lysis-related genes, including endolysin and spanin. The increased lytic activity of G3_vOTU202 may have contributed, at least in part, to the reduced relative abundance of *Oceanospirillales* observed under the +4°C treatment.

The relative abundance of *Flavobacteriia*-infecting phages decreased markedly in the +1.5°C treatment compared with the control. In contrast, *Flavobacteriia* reached its highest relative abundance in this treatment, while its overall metabolic activity was lowest. Several hypotheses may explain this apparent decoupling between host abundance and phage abundance. First, phage abundance and activity are not always positively correlated with host abundance; in some cases, phage dynamics may be more closely linked to host activity (Pratama et al., 2026). This is consistent with our observations, as the decline in *Flavobacteriia*-infecting phages coincided with reduced *Flavobacteriia* metabolic activity in the +1.5°C treatment. Low host activity may provide less favourable conditions for phage replication and production (M. Zhang et al., 2022). Second, the *Flavobacteriia* community in the +1.5°C treatment may have differed compositionally from that in the control, potentially due to shifts in sea-ice habitat conditions and nutrient availability (Dawson et al., 2023). Newly dominant *Flavobacteriia* populations, species, or strains may have been less susceptible to the phages assembled in this study, resulting in a decoupling between host and viral dynamics. In the +4°C treatment, the relative abundance of *Flavobacteriia*-infecting phages was even lower, likely reflecting the reduced abundance of *Flavobacteriia* hosts under this treatment. In other words, lower host availability may have reduced the likelihood of virus–host encounter and infection.

This study also briefly examined virus–eukaryote associations across the three treatments. RNA viruses and NCVs are considered major viral groups associated with eukaryotic hosts. In the present study, the RNA viral community was consistently dominated by *Lenarviricota*, particularly members of the families *Mitoviridae* and *Narnaviridae*, across all three sea-ice treatments. This pattern contrasts with previous studies of Antarctic coastal waters, which highlighted the importance of diatom-infecting RNA viruses, especially members of the order *Picornavirales*, during summer phytoplankton blooms (Alarcón-Schumacher et al., 2019; Miranda et al., 2016). These contrasting patterns likely reflect differences in RNA viral community composition between sea-ice and seawater environments, as well as between bloom and non-bloom conditions, even within Antarctic ecosystems. In addition, *Picornavirales* commonly establish lytic infections, whereas *Mitoviridae* and *Narnaviridae* are generally associated with cryptic or persistent infections. Their contrasting dominance may therefore also indicate differences in the prevailing viral infection strategies across habitats and environmental conditions. Despite the consistent dominance of *Lenarviricota*, *Marnaviridae* showed a higher relative abundance in the +1.5°C treatment than in the control and +4°C treatments. *Marnaviridae* are well-characterised viruses of microalgae, including several species known to infect diatoms such as *Chaetoceros* and *Rhizosolenia* (Lefkowitz et al., 2026). Similarly, *Mesomimiviridae* and members of the order *Algavirales*, both belonging to the NCVs, were also more abundant in the +1.5°C treatment. *Mesomimiviridae* include viruses infecting haptophytes, whereas *Algavirales* infect a broad range of microalgal hosts, including haptophytes, picoeukaryotes, green algae, and brown algae (Lefkowitz et al., 2026).

Collectively, these patterns suggest that virus–algae interactions may have been enhanced under the +1.5°C treatment. Previous research suggested that the environmental and host conditions that optimise RNA viral infection of microalgae are highly virus– and host-specific (Demory et al., 2017; Kranzler et al., 2021; Nagasaki et al., 2003; Shirai et al., 2008).

Nevertheless, here, it is hypothesised that the moderate warming and limited sea-ice melting imposed by the +1.5°C treatment created a transiently favourable window for these algae-infecting viruses. These conditions may have stimulated host metabolic activity and thus viral replication without imposing the stronger physiological and osmotic stress associated with the +4°C treatment.

### Lysogenic to lytic cycle transition in *Gammaproteobacteria*-infecting phages under the +4°C treatment

*Gammaproteobacteria*-infecting temperate phages exhibited prominent elevated expression of lysis-related genes (e.g., excisionases, endolysins, and spanins) at the +4°C treatment, suggesting a lysogenic to lytic cycle transition under this treatment. Previous research suggested many environmental factors can trigger the life cycle transitions of temperate phages, including temperature, salinity, pollutants, UV, nutrients and superinfection (M. Zhang et al., 2022). Temperature change is an important factor for phage life cycle decision making (M. Zhang et al., 2022). Previous studies reported warming or heating, for example, temperature increasing from 4 or 24°C to 35°C, can cause lytic inductions for prophages in cyanobacteria and ammonia oxidizing bacteria (Choi et al., 2010; Chu et al., 2011). However, the mechanism of the temperature-induced phage life cycle transition is still largely unknown. For this study, it is hard to conclude the warming solely can explain the phage lytic induction at the +4°C treatment, as 4°C temperature change may not be enough to trigger the life cycle transition directly. The more likely explanation was warming caused the sea ice melting, then result in freshening/salinity shift and sea-ice microhabitat reconstruction and disturbance, thereby influencing the resident bacterial status and virus-host interactions.

Obvious sea ice melting was observed for the +4°C treatment. The increased activity of nhaB gene (responsible for tolerance to low sodium concentrations) also supported the freshening/decreased salinity condition under this treatment (Pinner et al., 1993). Previous research found that a huge change in salinity (either increase or decrease) can cause life cycle switch for temperate phages (Pfeifer et al., 2019; M. Zhang et al., 2022). Salt stress can cause lysogenic to lytic switch of λ phages by influencing repressor-DNA interaction (Shkilnyj & Koudelka, 2007). Different salt concentration can also affect the bacterial host metabolic activity, thereby influencing the phage life cycle transitions (Williamson & Paul, 2006; Zang et al., 2024). Salt concentration can also influence (positively or negatively) the phage adsorptions to hosts, which may be taken to account when phages make life cycle decision (M. Zhang et al., 2022). So far, for this study here, it is hard to determine how freshening/salinity led to the phage life cycle change at the +4°C treatment, but freshening is still considered as a highly suspicious contributor.

It is evident that *Gammaproteobacteria* experienced oxidative stress in the +4°C treatment, given the high activity of antioxidant enzymes, such as *tpx*, *oxyR* and *ahpC*. Previous studies found oxidative stress can cause DNA damage and then activate the SOS response (e.g., recA repair system), trigging the phage lysogenic to lytic switch (Brady et al., 2021; M. Zhang et al., 2022). Although for this study, the DNA damage/SOS response activity in *Gammaproteobacteria* was not highest at +4°C treatment (highest at +1.5°C treatment), it is still highly suspected that oxidative stress is a crucial contributor for phage lytic induction in the +4°C treatment. The question is where the high oxidative stress came from? Based on previous research, warming or freshening was not evident source for oxidative stress, while the most common source for water environments was UV (Imlay, 2019). UV radiation can induce reactive oxygen species (ROS) in surface waters by photochemically exciting dissolved organic matter (DOM) and other light-absorbing compounds (Imlay, 2019). However, the incubation experiment here was conducted indoor using the artificial light, so UV radiation level should be very low and would not cause strong oxidative stress. Here, one possible explanation for the high oxidative stress was proposed, that is, the strong sea ice melting led to the intense reconstruction and disturbance of sea-ice microhabitat, forcing the resident bacteria moving from a stable environment to a more volatile environment, finally causing these oxidative stresses. Overall, irrespective of its origin, oxidative stress is likely a key factor triggering the lysogenic-to-lytic switch in phages under the +4°C treatment.

The activity of many major antiviral defence systems in *Gammaproteobacteria*, including CRISPR-Cas, Lamassu-Fam, CBASS, Gabija and dGTPase, decreased under the +4°C treatment compared with the control and +1.5°C treatments. These systems can protect prokaryotes from phage infection through different mechanisms, including direct inhibition of viral reproduction and viral clearance, as reported for CRISPR-Cas, dGTPase and Gabija (Cheng et al., 2023; López-Beltrán et al., 2024; Tal et al., 2022), or infection-triggered abortive responses such as programmed cell death or growth arrest, as reported for Lamassu-Fam, CBASS and Gabija (Cheng et al., 2023; Duncan-Lowey et al., 2021; Robins et al., 2024). The reduced activity of these defence systems under the +4°C treatment may be explained by two non-exclusive mechanisms. First, enhanced lytic infection and lysis may have altered the transcriptional state or taxonomic composition of *Gammaproteobacteria*, influencing the overall activity pattern of defence systems in *Gammaproteobacteria* populations. Second, environmental changes and stresses associated with sea-ice melting may suppress the activity of some defence systems or favor *Gammaproteobacteria* lineages with lower baseline defence capacity (Gu et al., 2026; Song et al., 2025; Xia et al., 2023). Therefore, the weakening of several major antiviral defence systems under +4°C may create a more permissive cellular or community state for prophage induction, lytic infection and viral replication. However, this interpretation remains hypothetical, because few studies have directly tested whether reduced bacterial antiviral defence activity can trigger phage lytic induction or lysogenic-to-lytic switching (Sasaki et al., 2023). Interestingly, this decrease was not universal: Belisama and Toutatis showed increased activity under the +4°C treatment, even though other abortive-infection-related systems such as Lamassu-Fam, CBASS and Gabija decreased. Belisama and Toutatis are recently described candidate defence systems whose mechanisms are still not fully resolved, but they are thought to prevent phage propagation through host growth arrest or cell death (Darracq et al., 2025). Their increased activity may therefore reflect a selective response of particular *Gammaproteobacteria* populations to stronger lytic viral pressure, rather than a broad activation of all abortive-infection systems.

### Study limitations and future directions

Several limitations of this study should be acknowledged. First, sequencing replicates were unavailable for both the metagenomic and metatranscriptomic datasets, which precluded formal statistical testing of treatment effects. Therefore, the observed differences among treatments should be interpreted as exploratory patterns rather than definitive quantitative estimates. Nevertheless, this study provides process-oriented evidence that viral community composition, candidate virus-host associations, and phage functional activity can shift rapidly under climate-relevant physical disturbance, particularly under the +4°C treatment. These findings generate testable hypotheses for future replicated experiments on how sea-ice habitat transformation may reshape viral-mediated microbial dynamics in polar ecosystems. Second, the experiment was conducted over a relatively short incubation period of three days. This duration was sufficient to detect marked shifts in bacteriophage communities and phage–bacterium associations, which may respond rapidly to environmental change. However, it may not have been long enough to capture slower changes in eukaryotic viral communities and their interactions with hosts. Future experiments should therefore include longer incubation periods and, ideally, multiple sampling time points to better characterise the temporal responses of eukaryotic viruses. Third, the quantity and quality of the assembled viral contigs, particularly the DNA viral vOTUs, were not optimal. This may have limited viral genome recovery, taxonomic classification, functional annotation, and host prediction. Future studies could improve genome reconstruction by combining deeper sequencing with long-read or third-generation sequencing technologies and more advanced hybrid assembly approaches. Finally, host prediction remains challenging for viruses from extreme environments, especially RNA viruses. Many viral vOTUs could not be assigned to hosts with high confidence or resolved to finer taxonomic levels, such as family, genus, or species. These uncertainties reflect the limited representation of polar viruses and their hosts in current reference databases, as well as the limitations of existing prediction algorithms. Continued expansion of polar reference genomes, cultivation-based virus–host systems, single-cell approaches, and improved bioinformatic methods will be required to achieve more comprehensive and reliable host assignments.

## Conclusion

This study provides one of the first integrated metagenomic and metatranscriptomic assessments of how warming and melt-associated freshening may reshape DNA and RNA viral communities in Antarctic sea ice. The two warming treatments revealed distinct modes of viral response. Under moderate warming (+1.5°C), DNA viral richness increased, largely associated with the greater recovery of NCVs, whereas DNA viral evenness declined because of the dominance of a few abundant *Caudoviricetes* vOTUs. RNA viruses showed their strongest response under this treatment, with increased richness, diversity, and predicted virus-host associations. In contrast, stronger warming and melting (+4°C) led to a simplified and more uneven DNA viral assemblage dominated by *Gammaproteobacteria*-associated phages, alongside increased expression of lysis-related genes and signatures consistent with enhanced temperate-phage activation. RNA viral diversity also declined relative to the +1.5°C treatment, suggesting that extensive melt and habitat disruption may constrain parts of the active eukaryotic viral network.

These patterns indicate that viral roles in Antarctic sea ice may shift across different stages of warming and melt. Moderate warming could create a transient window in which viral interactions with eukaryotic hosts, including putative algal viruses, become more prominent. If such viruses infect sympagic algae, their increased representation or activity may influence algal turnover within sea ice, alter the viability and composition of algal cells released during melt, and potentially affect the seed populations that contribute to under-ice or coastal phytoplankton blooms. By contrast, under stronger warming and more extensive melting, the viral community appeared to move toward *Gammaproteobacteria*-phage dominance and enhanced lytic activity, which may redirect organic matter from host biomass accumulation toward dissolved organic matter release and microbial recycling. Although these ecosystem-level consequences remain inferential, they suggest that warming-driven changes in sea-ice viruses could affect not only viral diversity but also carbon flow, host succession, and the coupling between sea-ice and pelagic microbial communities.

Overall, our findings suggest that Antarctic sea-ice viruses are sensitive responders to warming and melt-associated freshening, and that their ecological functions may change nonlinearly with the intensity of environmental disturbance. Rather than acting only as passive members of the sea-ice microbiome, viruses may participate in determining how microbial communities reorganize as sea-ice habitats warm, freshen, and deteriorate. Future studies combining replicated time-series experiments, direct infection assays, and paired sea-ice-water column sampling will be essential for testing whether the inferred changes in algal-virus and phage activity translate into measurable impacts on bloom development, microbial food-web structure, and biogeochemical cycling in a changing Antarctic sea-ice ecosystem.

## Author contributions

CZ, FK, YL, AM conceived and designed this study. FK conducted the ex situ experiment and collected the samples. CZ and HY performed the bioinformatic analyses. CZ wrote the draft manuscript. FK, AM, YL revised the manuscript. FK, AM, VL, YL, MW supervised this project. FK, AM, VL, MW acquired the funding.

## Acknowledgments

We acknowledge the computational resources and support provided by the High-Performance Biological Supercomputing Center at Ocean University of China and the European Galaxy platform for the bioinformatics analyses conducted in this study. We sincerely thank Yinghuan Xie for assistance with CMCC-ESM2 modelling; Hongbing Shao and Pam Quayle for laboratory assistance; Jianhua Sun and Shujuan Sun for their assistance and guidance with experimental work and RNA virus bioinformatics analyses; Xinran Zhang and Shouzheng Wang for facilitating access to computational servers; and Michael Charleston and Meiaoxue Han for their valuable guidance and support in bioinformatics analyses.

