## Supplemental Figures for "Warming and melt-driven freshening reorganize DNA and RNA viromes in Antarctic sea ice"

### Supplementary Material

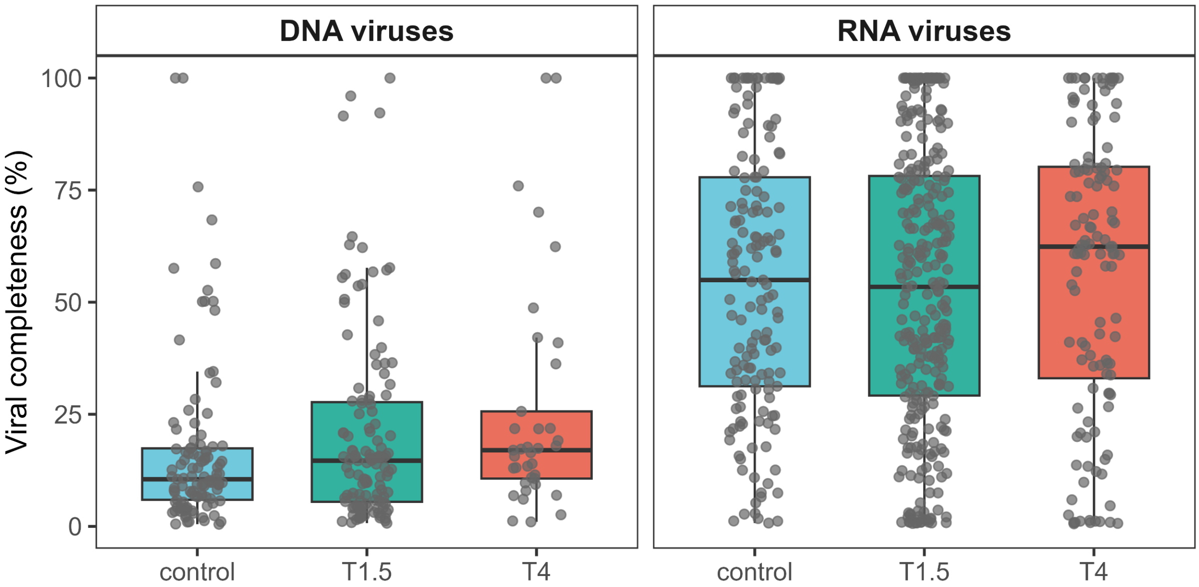


Figure 1. Completeness distribution of DNA and RNA viral genomes under different temperature treatments. Boxplots showing the completeness (%) of recovered viral genomes under control, 1.5°C warming (T1.5), and 4°C warming (T4) treatments for DNA viruses (left panel) and RNA viruses (right panel). Each point represents an individual viral contig. Boxes indicate the interquartile range (IQR), the horizontal line within each box represents the median, and whiskers extend to 1.5 × IQR. Viral completeness values were calculated by CheckV version 1.5.

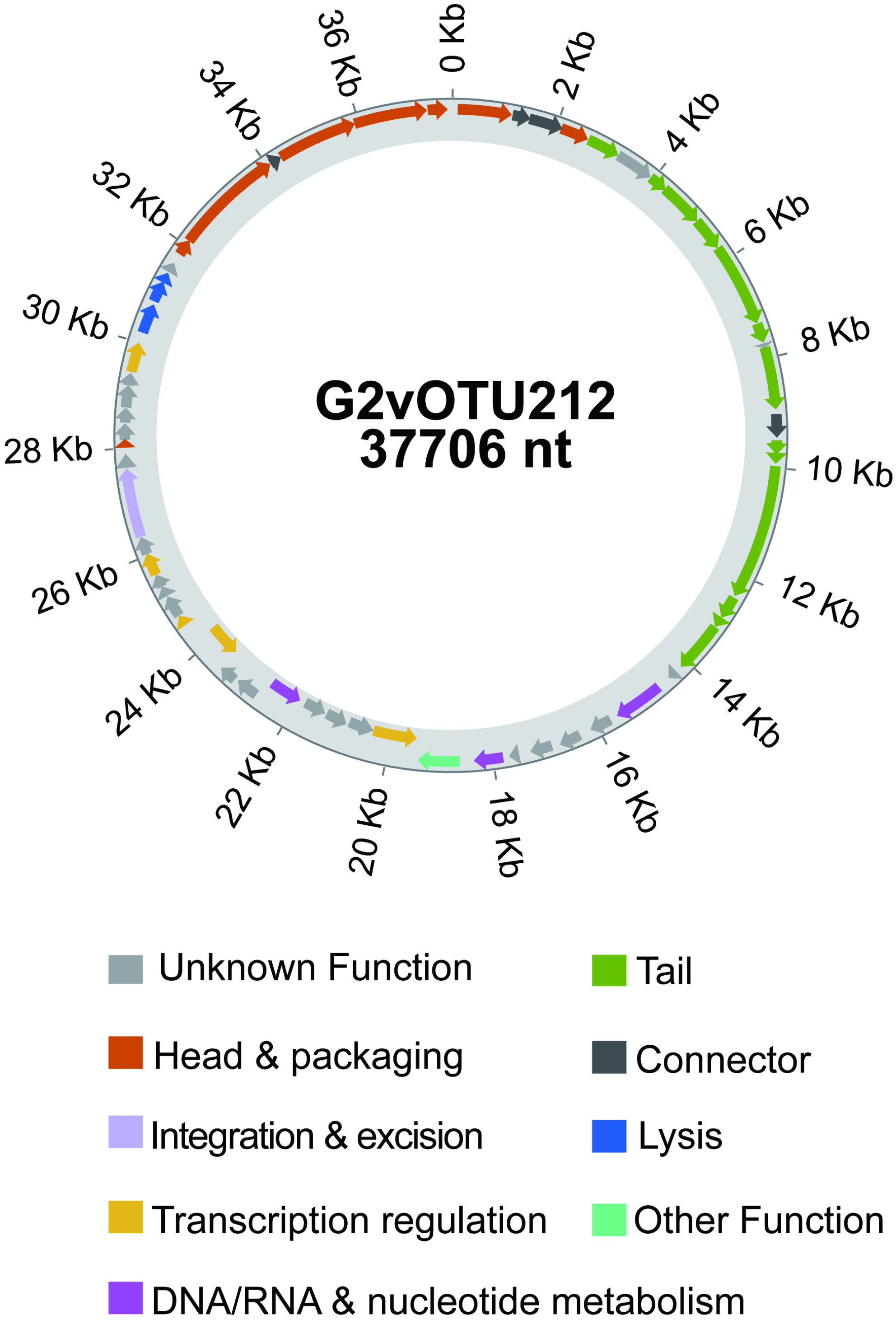



Figure 2. Genome organization and functional annotation of the representative *Caudoviricetes* vOTU G2vOTU212. Open reading frames are shown according to their genomic positions and predicted functional categories. Functional annotation and genome visualization were performed using Pharokka and Phold.

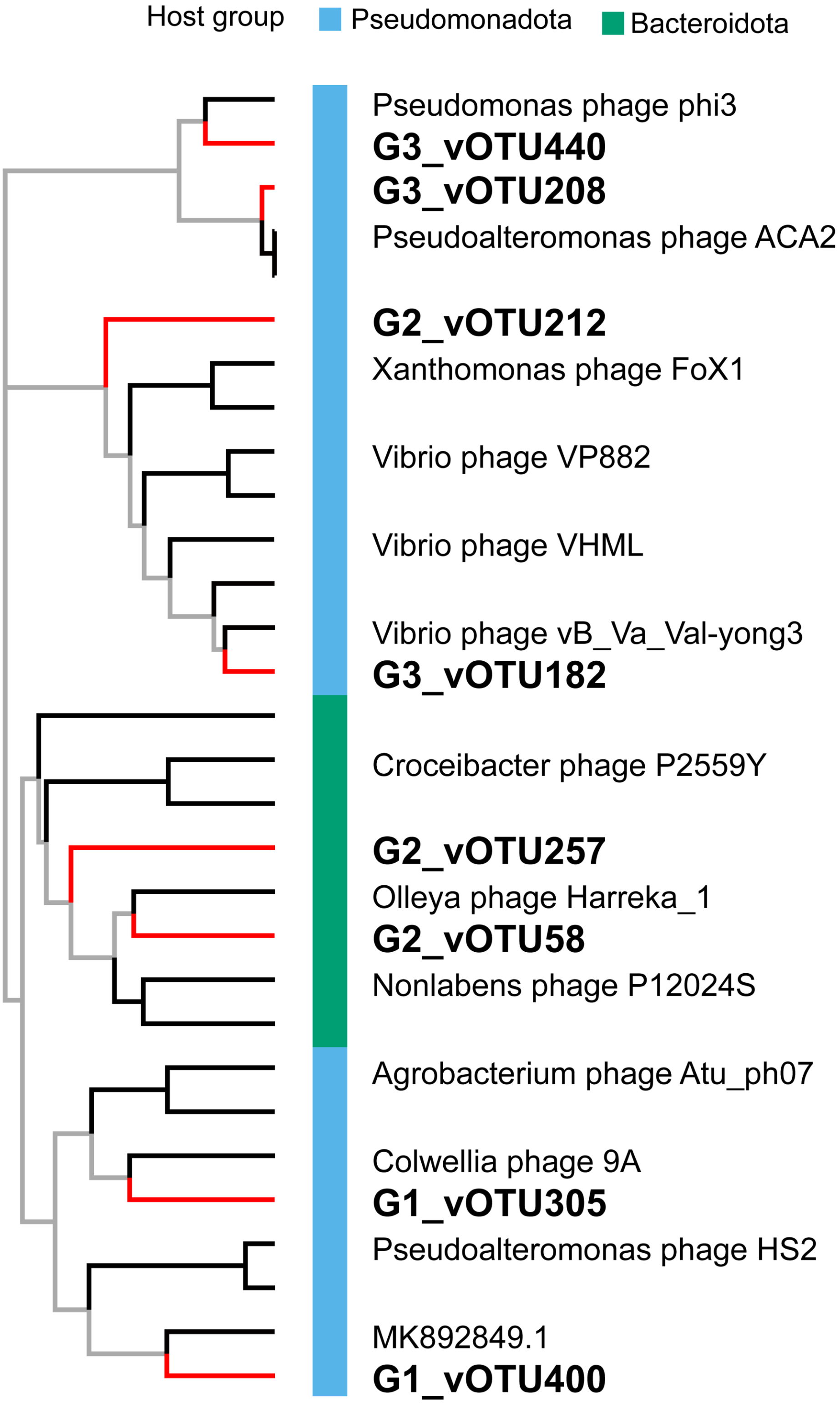


Figure 3. Whole-genome proteomic tree of high-confidence dsDNA bacteriophages identified in Antarctic sea ice samples. The tree was constructed using ViPTree based on whole-genome proteomic similarities. Red branches indicate bacteriophage vOTUs recovered in this study. Predicted host groups are shown as colored bars adjacent to the tree.

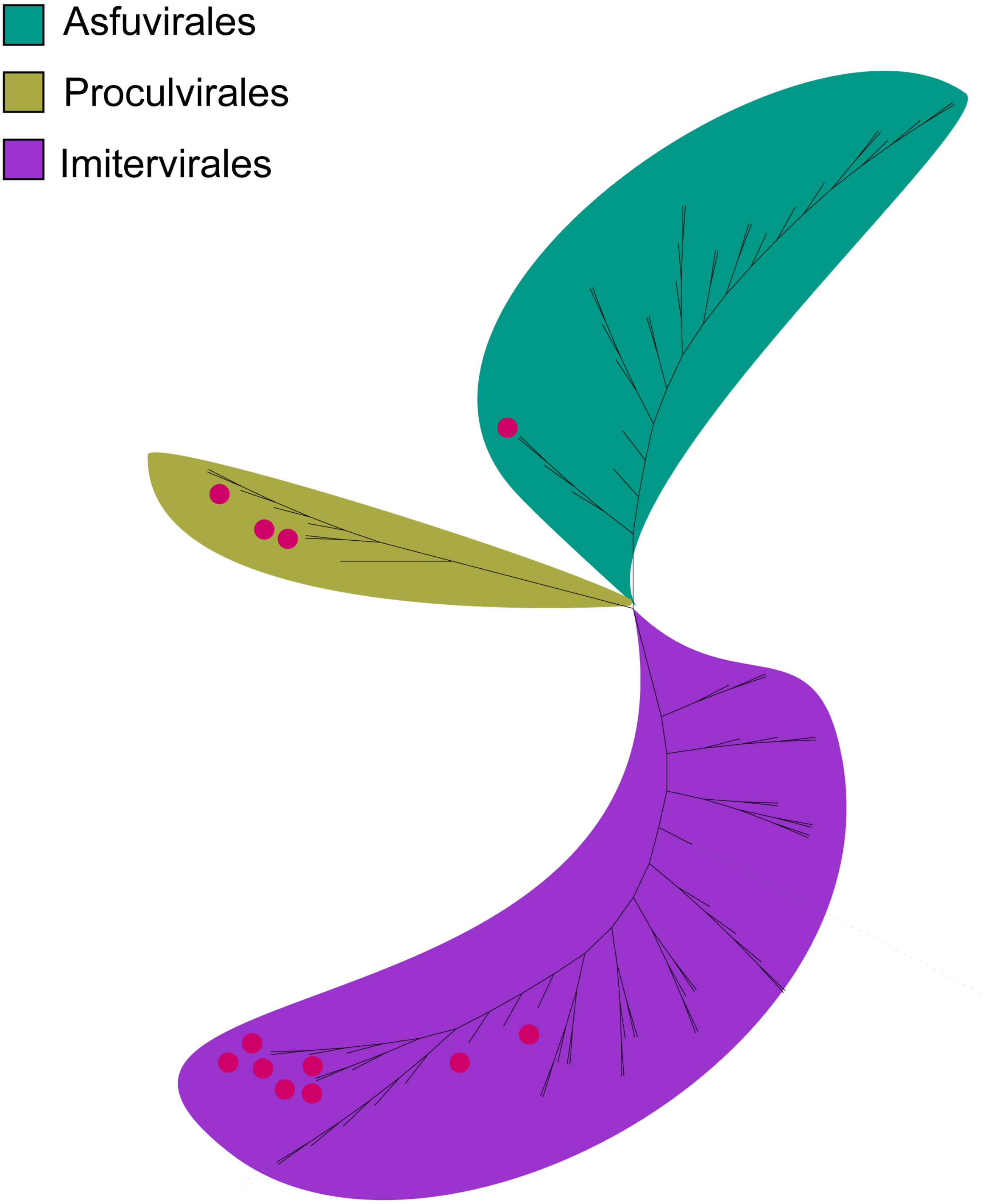


Figure 4. Phylogenetic placement of NCVs identified in Antarctic sea ice samples. Red dots indicate NCV sequences recovered in this study. NCV Marker genes were identified using ncldv_markersearch, and phylogenetic reconstruction was performed using NuPhylo, IQ-TREE, and Weighted ASTRAL.

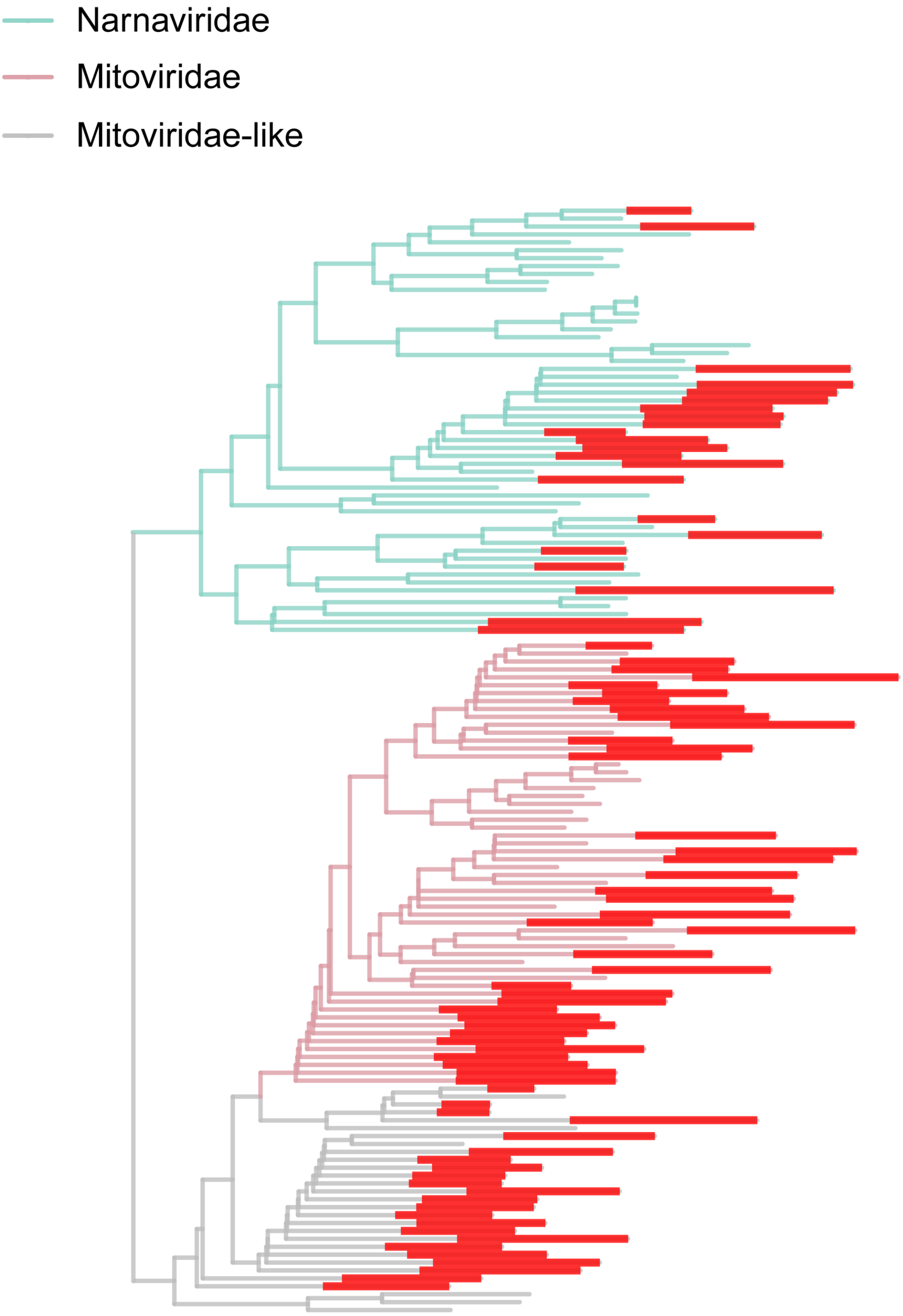


Figure 5. RdRP-based phylogenetic tree of *Narnaviridae*, *Mitoviridae*, and *Mitoviridae*-like RNA viruses identified in Antarctic sea ice samples. Red branch highlights indicate RNA viral vOTUs recovered in this study. The tree was constructed using VirID based on a comprehensive RdRP database.

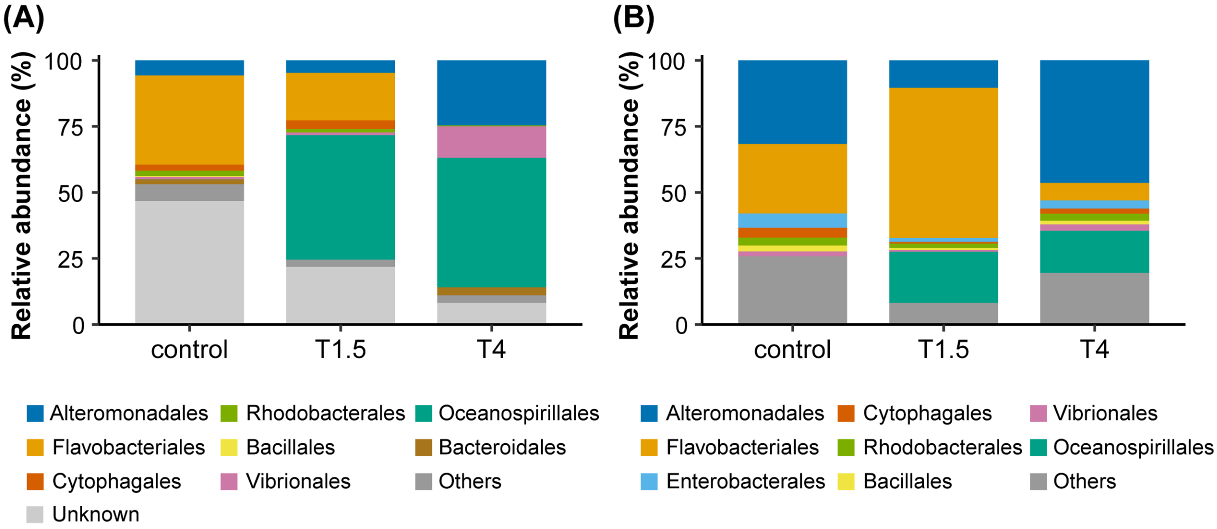



Figure 6. Order-level composition of bacteriophage host predictions and prokaryotic communities across temperature treatments. Relative abundance (%) of (a) DNA bacteriophage host predictions and (b) prokaryotic community composition at the order level in control, +1.5°C, and +4°C sea ice microcosm treatments. Phage host predictions were inferred from iPHoP and CHERRY-based taxonomic assignments, while prokaryotic community composition was derived from Kraken2–Bracken analyses. Low-abundance taxa are grouped into “Others”. Values are shown as relative abundance based on total classified reads (prokaryotes) or total assigned viral abundance (phage host predictions).

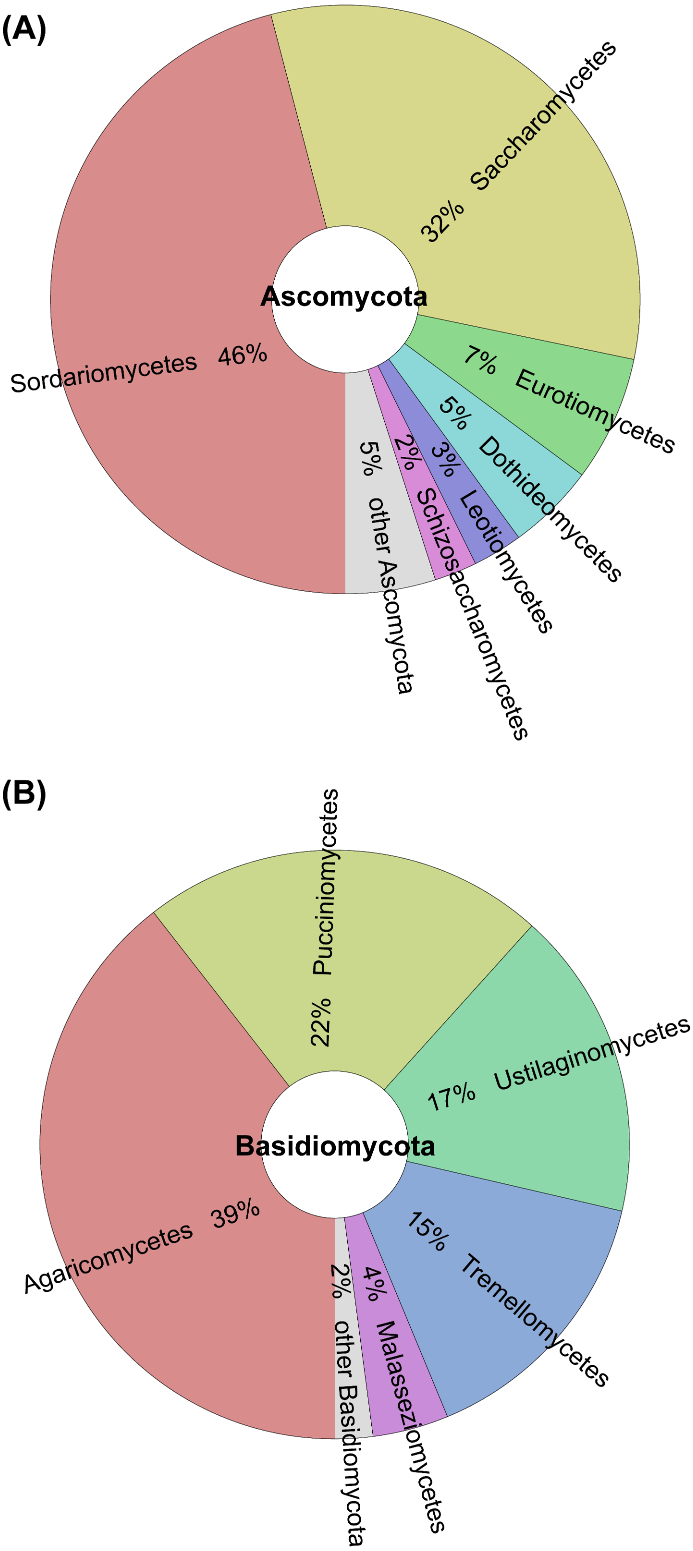


Figure 7. Class-level community composition of the two dominant fungal phyla, *Ascomycota* (A) and *Basidiomycota* (B), in our sea ice samples. Read counts and relative abundances of fungal species were estimated using Kraken2–Bracken. Class-level taxonomic profiles were visualized as Krona pie charts.

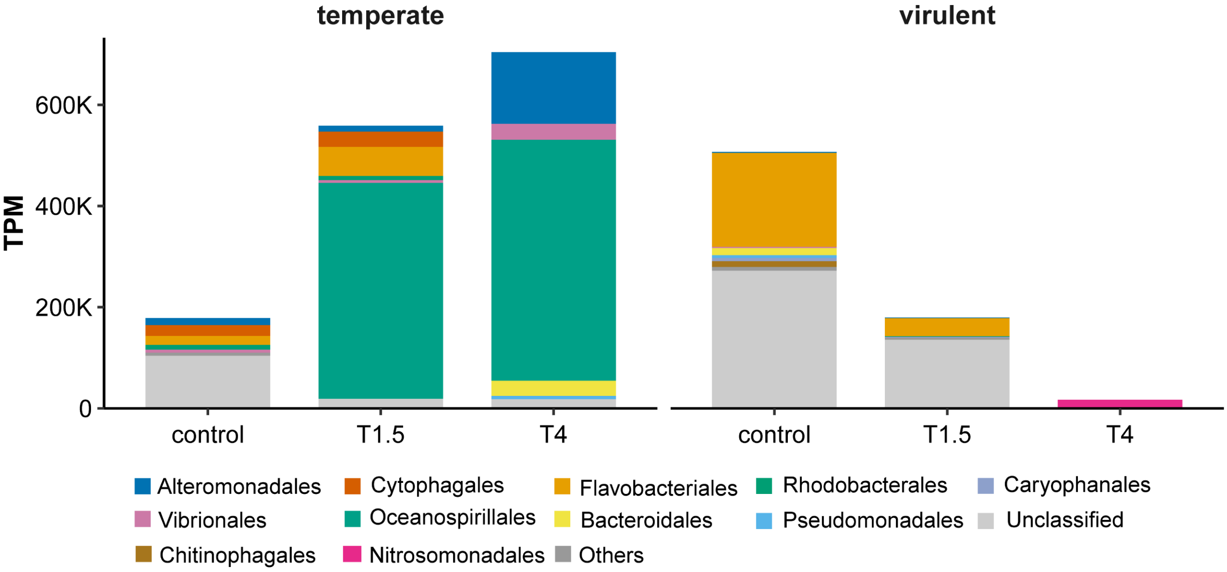


Figure 8. Order-level host compositions of temperate and virulent bacteriophages across temperature treatments. Host assignments were inferred using iPHoP and CHERRY. Values are shown as summed TPM abundance of bacteriophage vOTUs assigned to each predicted host order. Temperate and virulent phages were identified based on prophage detection, lysogeny-associated marker genes, and consensus lifestyle predictions from PhaTYP, ProkBERT PhaStyle, and DeePhage.

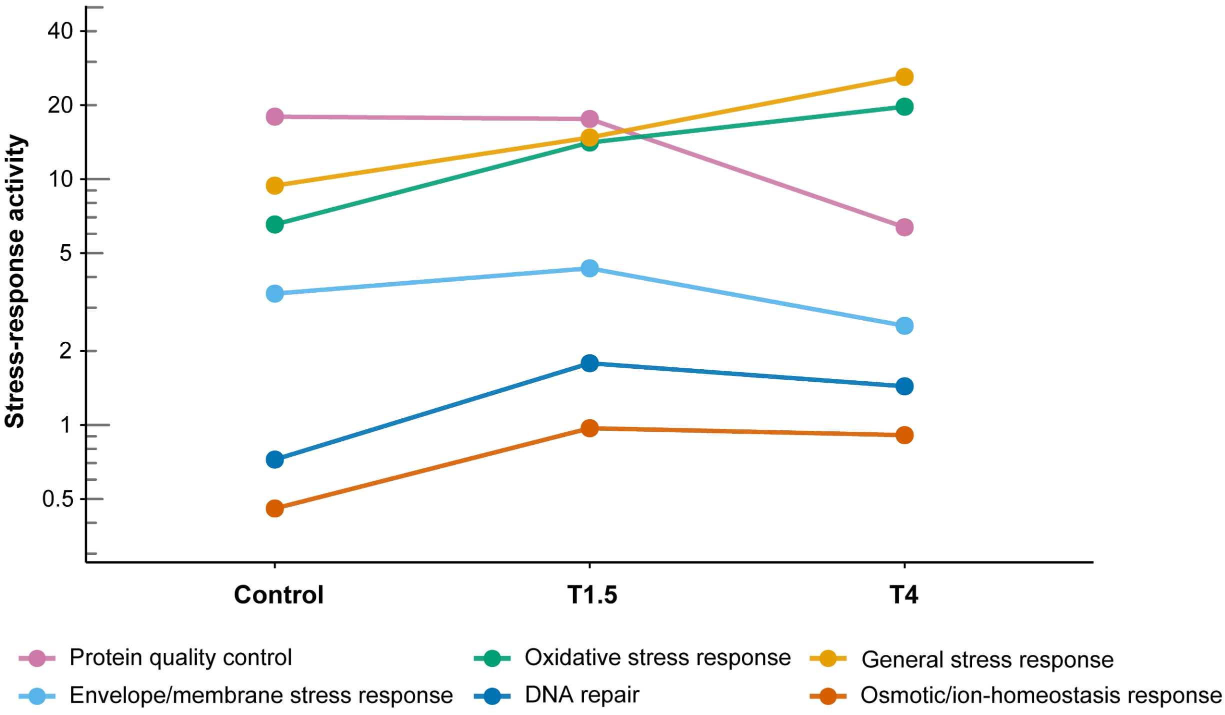


Figure 9. Stress-response category activity in *Gammaproteobacteria* across temperature treatments. Relative transcriptional activity (y-axis) was calculated for each stress-response category as the summed RNA RPKM divided by the summed DNA RPKM of all *Gammaproteobacteria*-associated genes assigned to that category. The y-axis is shown on a log10 scale. Categories included protein quality control, oxidative stress response, general stress response, envelope/membrane stress response, DNA repair, and osmotic/ion-homeostasis response.
